# Hot, cheap, and fair: considering conservation value, costs and social impacts for genetic diversity in protected areas

**DOI:** 10.64898/2026.12.01.770498

**Authors:** Andrea Chiocchio, Chiara Serafini, Nina Santostasi, Roberta Bisconti, Luigi Maiorano, Daniele Canestrelli

## Abstract

**Aim:** Global biodiversity conservation frameworks call for both the expansion of protected areas and the conservation of genetic diversity, while accounting for socioeconomic sustainability. Yet genetic diversity remains poorly integrated into spatial conservation planning. We developed a framework to identify how and where protected areas should be expanded to safeguard the long-term persistence of genetic diversity while minimizing associated socioeconomic costs.

**Location:** Italian Peninsula, Western Europe.

**Taxon:** Terrestrial non-volant vertebrates.

**Methods:** We projected spatially explicit maps of population genetic diversity under future climate scenarios to identify climate refugia for genetic diversity, *i.e.* current genetic diversity hotspots expected to persist through time, in the face of climate change. Then, we applied spatial prioritization analysis to identify the minimum-cost expansion of the existing protected-area network required to meet lineage-specific conservation targets, while accounting for opportunity costs.

**Results:** Existing protected areas covered, on average, only 28% of existing climate refugia for genetic diversity. We identified 8,441 km² of additional priority areas for the conservation of genetic diversity to be included into the protected-area network. Forests covered 46% of these areas, followed by croplands (28%), and barren lands (13%), whereas urban areas were absent. Notably, croplands and forests selected as priority areas had markedly lower opportunity costs (11.0% and 10.2%, respectively) if compared to the average cost the same land-cover classes calculated over the entire study area. Finally, 63% of priority areas were contiguous with existing protected areas, and 15% were already covered by Natura 2000 sites, potentially facilitating their inclusion into the protected-area network.

**Main conclusions:** Although climate refugia for genetic diversity remain poorly represented within the current protected-area network, closing these conservation gaps may entail relatively low socioeconomic costs. Targeted expansion of existing protected areas, together with strategic upgrading of Natura 2000 sites, could provide a practical and cost-efficient route to meeting global area-based conservation targets while safeguarding biodiversity’s evolutionary potential.

## Introduction

By reducing and controlling anthropogenic pressures, protected areas represent one of the most effective and widely adopted strategies for conserving biodiversity in the face of global change (Watson et al., 2014; Gray et al., 2016; Geldman et al., 2019). Depending on their size and spatial context (Maiorano et al. 2009; Li et al. 2024, Zhao and Costello), protected areas are expected to counteract habitat degradation, preserve ecosystem functionality, and maintain viable populations of endangered species (Castro et al., 2015; Joppa and Pfaff, 2010; Maxwell et al., 2020; Rodriguez et al., 2020). Therefore, the selection of areas to be protected plays a central role in determining the overall success of conservation efforts (Rodrigues et al., 2004; Jung et al., 2021; Hanson et al., 2020). Historically, protected areas were primarily established to safeguard critical habitats or selected species perceived as threatened or at risk (Maxwell et al., 2020). Although effective for several taxa (Gray et al., 2016) and habitats (Geldmann et al., 2013), this approach has also generated marked biases in biodiversity representation, favoring taxa for which biological information is more readily available (Troudet et al., 2017; Titley et al., 2017; Dapporto et al., 2026) while neglecting less charismatic and comparatively understudied groups (Rodrigues et al., 2004; Zeng et al., 2023). Yet, these overlooked groups account for a substantial proportion of global biodiversity (Adamo et al., 2022; IUCN, 2025). Moreover, protected areas have often been designated in regions of limited economic interest without a specific focus on their natural value, a pragmatic choice aimed at minimizing social conflict and economic costs associated with restrictions on human activities (Margules & Pressey, 2000). The development of spatially explicit data and analytical tools, such as spatial conservation planning (Margules & Pressey, 2000), enabled the identification of broad-scale biodiversity patterns and the evaluation of conservation effectiveness, prompting assessments of whether existing protected-area networks are representative of biodiversity distribution. These assessments have consistently highlighted substantial gaps in spatial, taxonomic, and functional coverage, indicating that current protected-area systems may fail to adequately represent key components of biodiversity (Zhao and Costello, 2026; Pimm et al., 2026, Zeng et al., 2023).

To improve the effectiveness of protected areas in contrasting the ongoing biodiversity crisis, the Convention on Biological Diversity (CBD) has set ambitious objectives to expand the protected area network worldwide. Central to this framework are Targets 3 and 4 in the Kunming–Montreal Global Biodiversity Framework (KMGBF), which call for the conservation of at least 30% of terrestrial, inland water, coastal, and marine areas by 2030, alongside the implementation of management and restoration actions improving ecosystem functionality and connectivity (CBD, 2022). Consequently, scientists have been engaged in providing evidence-based guidance to support stakeholders and conservation practitioners in the strategic expansion of protected-area systems (Sinclair et al., 2018; Giakoumi et al., 2025; da Silva et al., 2026).

In this frame, biodiversity hotspots emerged as key areas for conservation. Hotspots are characterized by exceptionally high levels of species, ecosystem, and genetic richness (Myers et al., 2000; Zachos and Habel, 2011), and thus represent areas where conservation actions can yield significantly higher ecological returns compared to non-hotspots (Mittermaier et al., 2006; Pimm et al., 2026). Their spatial identification has therefore become a cornerstone of conservation planning, offering a quantitative basis for prioritizing areas where the expansion of protected and conserved areas is expected to most effectively enhance the representation of biodiversity across taxonomic, functional, and evolutionary dimensions. However, hotspot-based approaches are strongly influenced by taxonomic and spatial biases in available data (Diniz-Filho et al., 2023; Ondo et al., 2024; Bowler et al., 2025), as well as by the choice of biodiversity indicators (Orme et al., 2005; Siddig et al., 2016; Bal et al., 2018), potentially limiting their ability to fully capture the multidimensional nature of biodiversity.

A critical role in biodiversity conservation is played by the hotspots of genetic diversity. Genetic diversity constitutes the fundamental basis of evolutionary processes and represents a key determinant of the long-term persistence of species, particularly under scenarios of environmental changes (Frankam 2003; Huges et al., 2008; Kardos et al., 2021). By providing the raw material for adaptation, genetic diversity enhances the evolutionary potential of populations to cope with novel and changing environmental conditions (Frankham, 2010; DeWoody et al., 2021; Andrello et al., 2022). Empirical evidence shows that populations harboring higher levels of genetic variation are more resilient to the negative consequences of genetic drift (van Oosterhout, 2020) and have higher chance to evolve adaptive responses to cope with changing environmental conditions (Allendorf et al., 2012; Forester et al., 2022). For these reasons, the conservation of genetic diversity has been explicitly committed as one of the main conservation target among scientists (Hoban et al., 2020; Pearman et al., 2024; Paz-Vinas et al., 2025; da Silva et al., 2026) and policymakers (*i.e.* KMGBF Target 4: CBD, 2022; European Nature Restoration Law: European Commission, 2022)., Mapping the spatial patterns of genetic diversity and identifying multi-taxon hotspots of genetic diversity (Hewitt, 2004, 2011; Hampe and Petit, 2005; Chiocchio et al., 2024a) can indeed provide valuable insights for defining priority areas that promote biodiversity conservation from an evolutionary perspective. The rapid accumulation of spatially explicit genetic data is enabling detailed assessments of the geographic distribution of genetic diversity and the identification of hotspot areas (e.g., Miraldo et al., 2016; Paz-Vinas et al., 2025). Once such priority areas are identified, their effective incorporation into protected-area networks remains contingent on the practical feasibility of conservation implementation. However, identifying where protection is most needed does not, by itself, ensure that protection can be achieved, since conservation actions must be reconciled with existing land uses and their associated socio-economic implications (Naaido et al., 2006). Opportunity costs (Adams et al., 2007) therefore represent a key implementation constraint, reflecting the economic trade-offs involved in converting or regulating land use for conservation (Spencer et al., 2025).

With this study, we assessed the costs of incorporating priority areas for genetic diversity conservation into the existing protected-area network. We focused on the Italian peninsula within the Mediterranean region, as it represents one of the major hotspots of genetic diversity in Europe (Hewitt, 2011). Furthermore, the highly heterogeneous intraspecific genetic structure across most Italian taxa (Chiocchio et al., 2024b) makes the peninsula an ideal setting to test spatial prioritization frameworks that integrate genetic diversity into conservation planning. Last, but not least, the Italian peninsula is well suited for assessing the opportunity costs of conservation, given its long history of human–environment interactions and extensive anthropogenic transformation of natural habitats. These conditions create a challenging context in which conservation priorities must be reconciled with long-established and spatially heterogeneous land uses. Relying on spatially explicit genetic information, and accounting for climate-driven habitat loss and the opportunity costs associated with converting land use for conservation, we assessed how protected-area expansion could improve the conservation of genetic diversity under climate changes. By jointly considering genetic diversity patterns, conservation costs and global changes, this study seeks to provide actionable information to support the implementation of genetic diversity conservation in line with international and regional policy frameworks, including the Kunming–Montreal Global Biodiversity Framework and the European Nature Restoration Law.

## Materials and methods

### Identification of climate refugia for genetic diversity

The study area covered the Italian peninsula, islands excluded. This region is characterized by marked topographic heterogeneity, owing to its extensive and complex coastline and the presence of the Apennine Mountain chain running along the peninsula. This physical complexity is coupled with pronounced bioclimatic diversity, as the region encompasses Mediterranean, Oceanic, Continental, and Alpine climates within a relatively limited area (roughly 131,000 km^2^; Peel et al., 2007). Within the Italian peninsula, many species show spatially complex patterns of intraspecific genetic structure, consistent with the role of the peninsula as structured glacial refugium and center of lineage diversification during Quaternary (Canestrelli et al., 2014; Hewitt, 2011; Schmitt et al., 2021).

To locate genetic diversity hotspots within the study area, we used the spatially explicit genetic diversity data generated by Chiocchio et al. (2024a) for 22 independent evolutionary lineages of terrestrial non-volant vertebrates endemic to the Italian peninsula, including 16 amphibian, three reptile, and three small mammal lineages. For each lineage, Chiocchio et al. (2024a) mapped the current spatial distribution of genetic diversity using both nuclear DNA (nDNA) and mitochondrial DNA (mtDNA) genetic markers. These distributions were subsequently projected into four future timeframes (2021–2040, 2041–2060, 2061–2080, and 2071–2100) under three shared socio-economic pathways (SSP1-2.6, SSP2-4.5, and SSP5-8.5), resulting in 12 projected genetic diversity layers for each lineage and marker type. Full methodological details on the generation and projection of genetic diversity maps are provided in Chiocchio et al. (2024a).

For each evolutionary lineage and genetic marker, we defined current and future genetic diversity hotspots as pixels within the top 2.5% of genetic diversity values under each timeframe and socio-economic scenario. We then identified future climate refugia for genetic diversity as areas classified as genetic diversity hotspots under current climatic conditions that retained hotspot status across all future timeframes. This analysis was conducted independently for each of the three socio-economic pathways (SSP1-2.6, SSP2-4.5, and SSP5-8.5), thereby generating a separate set of climate refugia for each scenario. These climate refugia were subsequently used as the conservation features in our spatial prioritization analyses.

### Spatial prioritization

The study area was divided into 250,379 planning units with a 1 km x 1 km resolution. A cost surface was derived from Spencer et al. (2025), considering the normalised opportunity cost of each planning unit. For each lineage we calculated a taxon-specific conservation target based on the total surface of its climate refugia for genetic diversity. Specifically, we assigned a conservation target of 100% to those lineages showing climate refugia with a total area ≤ 500 km² and a conservation target of 30% to those lineages showing climate refugia with a total area ≥ 3000 km². For lineages with climate refugia areas between 500 km² and 3000 km², we calculated the conservation targets as linear interpolation of the areas (Rodrigues et al. 2004) and identified the existing conservation gaps in existing protected areas and Natura 2000 areas in a classical gap analysis framework (e.g., Maiorano et al. 2007). Existing protected areas, being recognized by national and regional authorities and formally in place with regulation and field enforcements (often with a zonation system excluding human activities from strictly protected areas; Cerini et al. 2026), were treated as already secured for conservation and were therefore locked into the prioritization, so that they were not identified as additional priority areas. Conversely, Natura 2000 sites were retained as available planning units in prioritization. Although they do not provide the same level of protection as formally protected areas, their existing conservation status and regulatory framework make them an intermediate conservation category that may facilitate future strengthening of protection. We therefore explicitly quantified their overlap with the identified priority areas. The spatial layers of existing protected areas (IUCN categories I–V) and Natura 2000 sites were provided by A. Chiarucci and collaborators (University of Bologna, unpublished data).

Then, we used *prioritizr* (Hanson et al., 2025) to minimize total costs while meeting the representation targets for all features, based on the study area, costs, targets, and features described above (Beyer et al., 2016; Hanson et al., 2025). To avoid spatial biases, all spatial layers were standardized to a 1 km resolution and projected using a Lambert equal-area projection. Spatial data processing was performed using the *terra* package (Hijmans et al. 2023), and optimization was carried out with the HiGHS solver (Huangfu & Hall 2018). Existing protected areas (IUCN categories I to V) were locked in the conservation planning process. We defined as priority areas for future conservation of genetic diversity those areas that represented the optimal solution to the conservation target we set (see above). Finally, we assessed the environmental characteristics of the priority areas considering topography (Robinson et al 2014) and landcover (Chen et. al., 2022). For each land-cover class we calculated the average cost over the entire study area and compared this cost with the average calculated for the same land cover class inside the priority areas. We also calculated the overlap of the priority areas with Natura 2000 sites.

## Results

### Climate refugia for genetic diversity and conservation targets

Overall, the different socio-economic scenarios produced highly consistent results, with only limited variation in the spatial patterns and outcomes identified across the different climatic scenarios. We therefore present and discuss here the results for the most pessimistic scenario, *i.e.* SSP5-8.5, while the corresponding results for all other scenarios are provided for consultation in the Supplementary Materials (see Tables S1-S2, and Fig. S1-S2).

On average, climate refugia for genetic diversity had a surface area of 805 km² for nDNA and 1,020 km² for mtDNA. Amphibians (n = 16) showed, on average, smaller refugia, with 610 km² for nDNA and 866 km² for mtDNA. Reptiles (n = 3) and mammals (n = 3) showed pronounced differences between mtDNA and nDNA, with reptiles having an average surface of 574 km² for nDNA and 2,406 km² for mtDNA, and mammals having 1,871 km² for nDNA and 455 km² for mtDNA. Refugium sizes ranged from a tiny 1 km² (for *Hyla intermedia* S, nDNA and *Salamandrina perspicillata*, mtDNA) to 5,689 km² (*Hyla intermedia* N, mtDNA; see Table 1). The maps of single-species climate refugia for genetic diversity for all the analysed species are provided as Supplementary Material (Fig. S3-S24).

**Table 1.** Area of the climate refugia and their corresponding conservation targets for both nuclear genetic diversity hotspots (nDNA) and mitochondrial genetic diversity hotspots (mtDNA).

| **Lineage** | **Area of the climate refugia (km<sup>2</sup>)** |  | **Target of protection** |  |
|  | **nDNA** | **mtDNA** | **nDNA** | **mtDNA** |
|---|---|---|---|---|
| *Bombina pachypus* | 2373 | 1925 | 48% | 60% |
| *Bufo bufo C* | 41 | 12 | 100% | 100% |
| *Bufo bufo S* | 128 | 34 | 100% | 100% |
| *Hyla intermedia N* | 365 | 5689 | 100% | 30% |
| *Hyla intermedia S* | 1 | 9 | 100% | 100% |
| *Lissotriton italicus N* | 113 | 9 | 100% | 100% |
| *Lissotriton italicus S* | 21 | 4 | 100% | 100% |
| *Lissotriton vulgaris meridionalis* | NA | 2996 | NA | 30% |
| *Myodes glareolus* | 15 | 29 | 100% | 100% |
| *Podarcis muralis* | NA | 1604 | NA | 69% |
| *Podarcis siculus* | 984 | 5618 | 86% | 100% |
| *Rana dalmatina* | 393 | 18 | 100% | 100% |
| *Rana italica* | 1275 | 1866 | 78% | 62% |
| *Rana latastei* | NA | 2111 | NA | 62% |
| *Salamandra salamandra* | 466 | 23 | 100% | 100% |
| *Salamandrina perspicillata* | 2351 | 1 | 48% | 100% |
| *Salamandrina terdigitata* | 716 | 48 | 94% | 100% |
| *Sciurus meridionalis* | 752 | 719 | 93% | 94% |
| *Talpa romana* | 4907 | 629 | 30% | 96% |
| *Testudo hermanni* | 193 | 59 | 100% | 100% |
| *Triturus carnifex N* | 28 | 5 | 100% | 100% |
| *Triturus carnifex S* | 8 | 64 | 100% | 100% |

On average, protected areas covered only 28% of the total future climate refugia. Only 4 future climate refugia were already completely covered by existing protected areas (mtDNA refugia for: *Bufo bufo* central Italian lineage*, Myodes glareolus, Salamandra Salamandra, Triturus carnifex* southern lineage), while for 6 the climate refugia were not protected at all (*Hyla intermedia southern lineage, Lissotriton italicus* southern lineage*, Triturus carnifex* northern lineage *-* both markers*; Myodes glareolus –* nDNA only*; Rana dalmatina* – mtDNA only; see Table 2). Four of these climate refugia were located in Calabria (*Lissotriton italicus* southern lineage, *Myodes glareolus*, *Rana dalmatina*), and always in proximity of existing protected areas (Pollino National Park, Serre Regional Park, and Sila National Park, respectively). The 2 remaining climate refugia are located in the northern part of the peninsula (*Hyla intermedia* southern lineage, *Triturus carnifex* northern lineage) and are contiguous to Natura 2000 sites.

**Table 2.** Area of the climate refugia for genetic diversity already covered by protected areas or by Natura 2000 sites.

| **Lineage** | **Inside protected areas** |  |  |  | **Inside Natura 2000 network** |  |  |  | **Total coverage (%)** |  |
|  | **Area** |  | **Coverage (%)** |  | **Area** |  | **Coverage (%)** |  |  |  |
|  | **nDNA** | **mtDNA** | **nDNA** | **mtDNA** | **nDNA** | **mtDNA** | **nDNA** | **mtDNA** | **nDNA** | **mtDNA** |
|---|---|---|---|---|---|---|---|---|---|---|
| *Bombina pachypus* | 795.63 | 528.55 | 34% | 27% | 172.99 | 105.2 | 7% | 5% | 41% | 32% |
| *Bufo bufo C* | 7.76 | 9.65 | 21% | 99% | 9.64 | 0.07 | 26% | 1% | 47% | 100% |
| *Bufo bufo S* | 38.67 | 10.44 | 32% | 42% | 12.59 | 1.32 | 10% | 5% | 42% | 47% |
| *Hyla intermedia N* | 30.15 | 127.64 | 8% | 2% | 54.48 | 675.27 | 15% | 12% | 23% | 14% |
| *Hyla intermedia S* | 0 | 0 | 0% | 0% | 0 | 1.34 | 0% | 15% | 0% | 15% |
| *Lissotriton italicus N* | 60.18 | 4.86 | 55% | 87% | 0.45 | 0 | 0% | 0% | 55% | 87% |
| *Lissotriton italicus S* | 0 | 0 | 0% | 0% | 0 | 0 | 0% | 0% | 0% | 0% |
| *Lissotriton vulgaris meridionalis* | NA | 354.83 | NA | 12% | NA | 72.12 | NA | 2% | NA | 14% |
| *Myodes glareolus* | 0 | 26.94 | 0% | 100% | 0 | 0 | 0% | 0% | 0% | 100% |
| *Podarcis muralis* | NA | 726.82 | NA | 45% | NA | 118.14 | NA | 7% | NA | 52% |
| *Podarcis siculus* | 105.02 | 265.95 | 11% | 5% | 91.41 | 271.46 | 9% | 5% | 20% | 10% |
| *Rana dalmatina* | 236.65 | 0 | 62% | 0% | 5.78 | 0 | 2% | 0% | 64% | 0% |
| *Rana italica* | 380.29 | 284.14 | 24% | 22% | 56.45 | 82.69 | 4% | 7% | 28% | 29% |
| *Rana latastei* | NA | 50.61 | NA | 3% | NA | 4.58 | NA | 0% | NA | 3% |
| *Salamandra salamandra* | 258.86 | 16.81 | 57% | 100% | 42.71 | 0 | 9% | 0% | 66% | 100% |
| *Salamandrina perspicillata* | 220.61 | 0.91 | 9% | 67% | 290.07 | 0 | 12% | 0% | 21% | 67% |
| *Salamandrina terdigitata* | 200.75 | 22.73 | 28% | 55% | 12.04 | 8.73 | 2% | 21% | 30% | 76% |
| *Sciurus meridionalis* | 565.31 | 438.18 | 76% | 61% | 8.68 | 10.11 | 1% | 1% | 77% | 62% |
| *Talpa romana* | 505.39 | 76.19 | 10% | 12% | 239.06 | 120.95 | 5% | 19% | 15% | 31% |
| *Testudo hermanni* | 86.52 | 13.55 | 47% | 25% | 21.21 | 3.51 | 12% | 7% | 59% | 32% |
| *Triturus carnifex N* | 0 | 0 | 0% | 0% | 0 | 0.05 | 0% | 4% | 0% | 4% |
| *Triturus carnifex S* | 7.81 | 6.87 | 100% | 11% | 0 | 15.31 | 0% | 25% | 100% | 36% |

Overall, the assigned conservation targets were relatively high, with a mean target of 85% across all analyzed taxa. This pattern was particularly pronounced for species and lineages distributed in the southern portion of the peninsula. Specifically, the majority of these southern taxa—including *Bufo bufo* S, *Hyla intermedia* S, *Lissotriton italicus* S, *Myodes glareolus*, *Rana dalmatina*, and *Triturus carnifex* S—required a maximum target of 100% for both nDNA and mtDNA hotspots. Conversely, the minimum conservation target (30%) was assigned to only four species/lineages (*Hyla intermedia* N, *Lissotriton vulgaris meridionalis*, *Podarcis siculus*, and *Talpa romana*).

### Spatial prioritization

We identified 8441 km^2^ of priority areas to complement the existing protected area system (Fig 1). Most of these priority areas were located in southern Italy. Of particular significance is an extensive, nearly continuous priority area stretching from the Matese Regional Park in Molise (central Italy) to the Aspromonte National Park in Calabria (the southernmost tip of the peninsula), spanning almost the entire central and southern Apennine mountain range. Noteworthy, most of these priority areas (63%) are contiguous to existing protected areas. Conversely, most priority areas identified in the north are small, fragmented, and isolated. These are predominantly located in Lombardy, Veneto, and Emilia-Romagna, and are consistently situated near permanent water bodies (e.g., the Comacchio Lagoon or Lake Maggiore).

**Figure 1.**
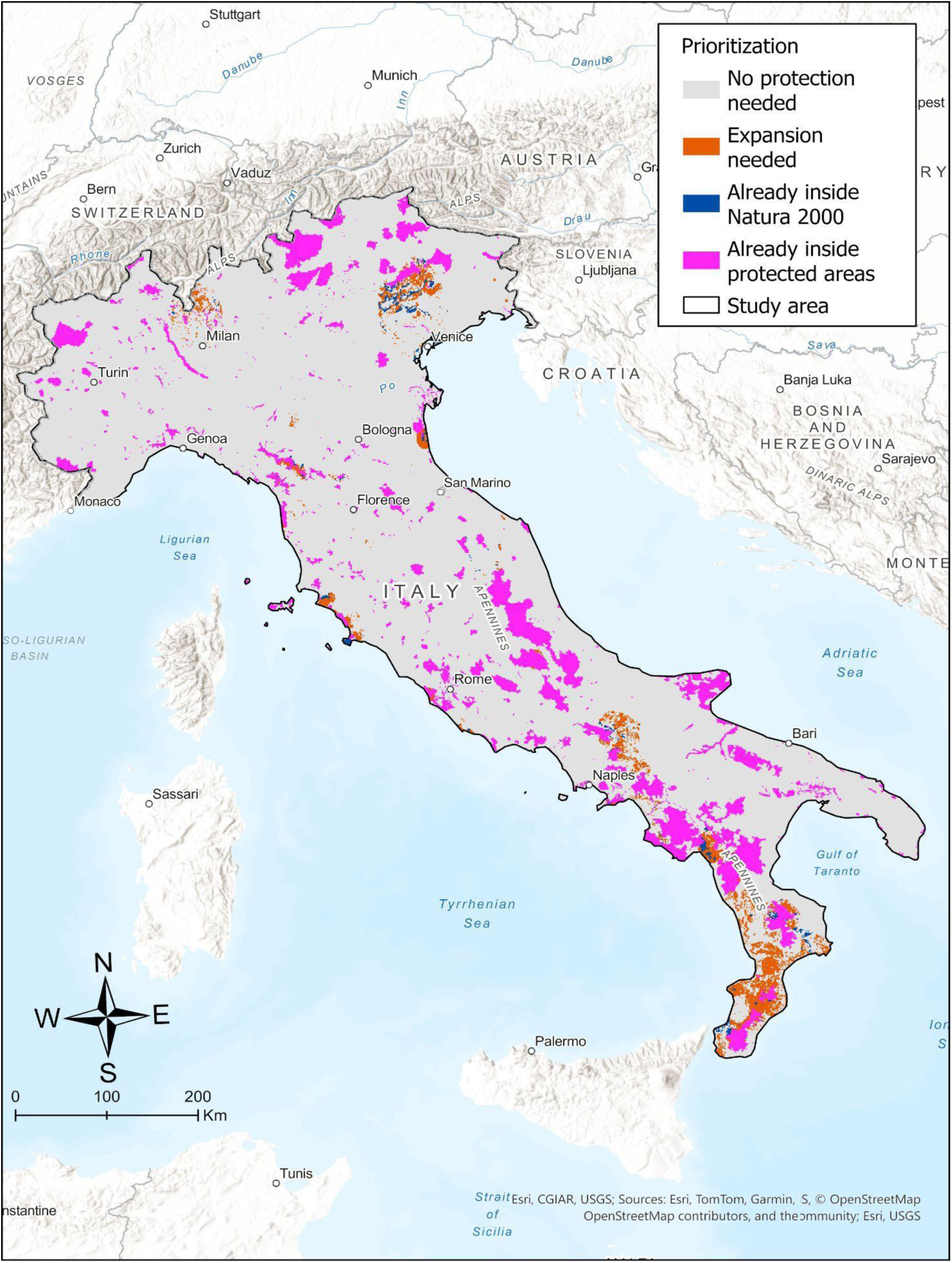
Spatial prioritization for the conservation of climatic refugia of nuclear (nDNA) and mitochondrial (mtDNA) genetic diversity under the SSP5-8.5 scenario. Areas identified as necessary to meet lineage-specific conservation targets, distinguished according to their current protection status: areas requiring expansion of the protected-area network (orange), areas already included within existing protected areas (magenta), areas already covered by the Natura 2000 network (blue), and areas not identified as priorities, according to the conservation targets selected in this study; the black line delineates the study area.

Priority areas were primarily located along the margins of mountainous regions (mean elevation = 482 m, SD = 346 m). Priority areas were predominantly covered by forests (46%), followed by croplands (28%), barren land (13%), grasslands (10%), and water bodies (2%) (Fig. 2a). Thus, forests and croplands together accounted for approximately three quarters of the area identified for protected-area expansion, while no urban areas were selected. Despite the predominance of these potentially productive land-cover types, their associated opportunity costs were remarkably low (Fig. 2b). Specifically, the mean opportunity cost of croplands and forests within priority areas represented only 11.0% and 10.18%, respectively, of the mean cost of the same land-cover classes across the entire study area. Relative costs were even lower for grasslands (0.97%) and water bodies (0.12%), while barren areas had no associated opportunity cost in the adopted cost layer.

**Figure 2.**
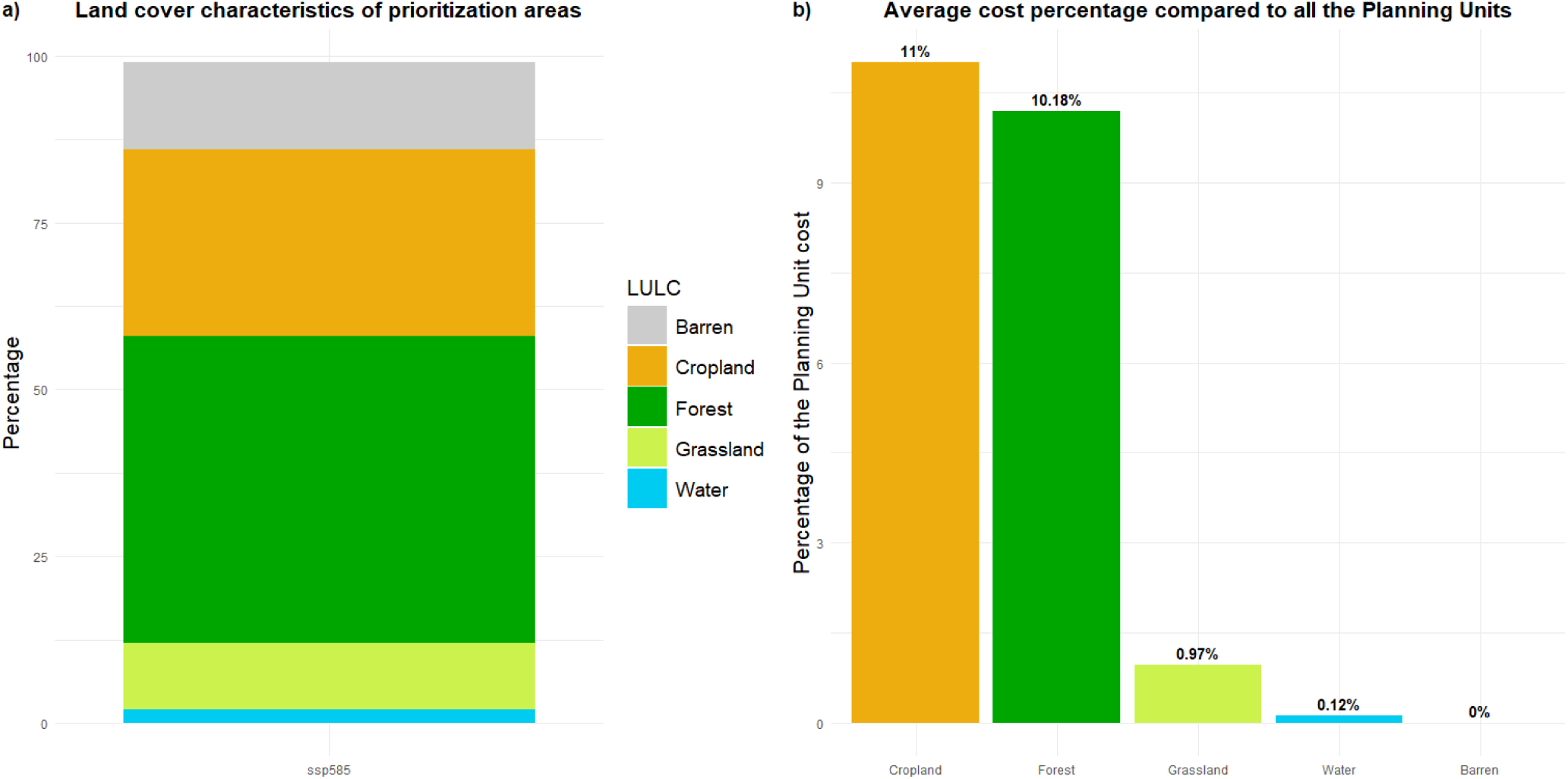
Land-cover composition and relative opportunity costs of priority areas identified under the SSP5-8.5 scenario. (a) Percentage of the total priority area covered by each land-use/land-cover (LULC) class. (b) Mean opportunity cost of priority areas for each LULC class, expressed as a percentage of the mean opportunity cost of the same land-cover class across the entire study area. Values below 100% indicate that priority areas occur in portions of each land-cover class with lower-than-average opportunity costs.

Finally, Natura 2000 sites cover 15% of the identified priority areas (1244 km^2^), representing a clear and easy priority for a first expansion of the existing protected areas by simply upgrading the sites into the national system of protected areas. In particular, Calabria hosts a number of Natura 2000 sites that, according to the gap analysis, already cover the highest number of species and/or lineages, particularly around the Sila massif and the Aspromonte.

## Discussion

As protected-area networks expand towards the global target of 30% coverage by 2030, a key challenge is ensuring that they also safeguard population genetic diversity, thereby preserving biodiversity’ adaptive potential. This study provides an operational framework to support these commitments, by identifying hotspots of genetic diversity currently lacking formal protection, and by quantifying the costs of incorporating them into protected-area networks, offering practical guidance for prioritizing conservation actions.

### Prioritizing the conservation of genetic diversity under global changes

Relying on current spatial patterns of genetic diversity and their future projections under climate-change scenarios, we identified a set of climate refugia for genetic diversity that are to be considered priority areas for the conservation of endemic terrestrial vertebrates of the Italian peninsula. The size of these areas varied widely among species, ranging from extremely small areas of only 1 km² to extensive areas exceeding 5600 km² (Table 1). This pronounced variation revealed a clear pattern of differentiation among taxonomic groups. Specifically, amphibians exhibited smaller climatic refugia for genetic diversity as compared to reptiles and mammals, which is consistent with their strong dependence on specific microclimatic and hydrological conditions (Hayden Bofill & Blom, 2024). Such ecological requirements, coupled with limited dispersal abilities, make amphibians particularly sensitive to climatic shifts (He et al., 2022, Luedtke et al., 2023), limiting their capacity to track suitable conditions under rapid climate change and thereby reducing the likelihood that their genetic diversity hotspots will be maintained over time. These differences highlight the importance of incorporating multiple taxonomic groups in spatial conservation planning, especially when considering dynamic processes such as climatic tolerance, population structure, and dispersal capacity, as their outcomes might vary substantially among taxa (Critchlow et al., 2022;).

The spatial configuration of priority areas revealed a marked geographic pattern across the study area. Areas requiring additional protection were strongly concentrated in southern Italy, where they formed an almost continuous belt along the southern Apennines; in contrast, priority areas in northern Italy were comparatively smaller and more fragmented (Figure 1). This pattern reflects the uneven distribution of genetic diversity across the study area, resulting from historical biogeographic and evolutionary processes linked to the formation of glacial refugia and patterns of secondary contact among populations in southern Italy (Canestrelli et al., 2010; Hewitt, 2011; Chiocchio et al., 2024b). From a conservation perspective, however, the most relevant finding is that a substantial part of this geographical signal is projected to persist under future climate scenarios, indicating that many areas currently harbouring high levels of intraspecific diversity may retain their importance through time. Accordingly, climatic refugia for genetic diversity represent areas where historically accumulated genetic diversity coincides with projected future suitability, thereby increasing the likelihood that such diversity will be maintained over time (Hampe and Petit, 2005; Keppel, 2024). The concentration of future conservation priorities in southern Italy therefore suggests that the historical processes responsible for generating present-day genetic diversity hotspots continue to leave a strong imprint on the geographic pattern of their future persistence (Chiocchio et al., 2024a). More broadly, the persistence of this historical signal highlights the importance of considering past biogeographic and evolutionary processes when aiming to conserve biodiversity through time.

Notably, climate refugia for genetic diversity were poorly represented within the current protected-area network, which covered on average only 28% of their extent. Only a few refugia were completely protected, while most received little or no formal protection (Table 2). This limited representation is not unexpected, since genetic diversity has historically played only a minor role in the designation of protected areas (Hoban et al., 2021). Nevertheless, the spatial configuration of the identified conservation gaps provides a relatively favourable starting point for their inclusion within the conservation areas. We identified approximately 8,441 km² of priority areas for the conservation of genetic diversity that should be incorporated into the existing protected-area network. Sixty-three percent of these priority areas were contiguous with existing protected areas, while approximately 15% were already included within Natura 2000 sites. Therefore, rather than requiring the establishment of an entirely new protected areas, the conservation of genetic diversity could be pursued by extending or strengthening already existing conservation areas. Being subject to some regulatory constraints and conservation objectives, Natura 2000 already represents a major component of the European ecological network and contributes to landscape connectiveness, although they cannot be considered equivalent to protected areas (Opermanis et al., 2012; Testolin et al., 2026). Strengthening their protection may therefore provide a direct route for closing some of the identified gaps.

### Accounting for the costs of conserving genetic diversity

A particularly relevant outcome of our prioritization exercise is the low opportunity cost associated with the areas required to meet genetic diversity conservation targets. Although almost three quarters of the priority areas are represented by forests and croplands, the two dominant productive land-cover classes, their mean opportunity costs were only about one tenth of the corresponding averages across the study area. Thus, meeting the conservation targets could largely be achieved within comparatively low-cost forests and agricultural landscapes. This result is particularly relevant because opportunity costs represent one of the main constraints to protected-area expansion, especially in densely populated and intensively used landscapes such as those of Europe. Explicit incorporation of spatial variation in conservation costs can substantially improve the efficiency of conservation planning by directing actions towards areas where biodiversity objectives can be achieved at lower economic cost (Naidoo et al., 2006; Venter et al., 2014 Carwardine et al., 2008; Adams, 2024). The absence of urban land from the priority network further reinforces this pattern. Urban land has the highest estimated opportunity cost among terrestrial land-use categories in Europe, and its avoidance substantially reduces the economic implications of protected-area expansion (Spencer et al., 2025).

Importantly, however, low opportunity costs should not be interpreted as indicating an absence of implementation costs or socioeconomic trade-offs. Opportunity costs quantify the economic benefits foregone when land is allocated to conservation rather than alternative uses, but do not encompass other components such as acquisition, management and transaction costs, nor potential social acceptance or conflicts associated with changes in land-use regulations (Naidoo et al., 2006; Spencer et al., 2025). Nevertheless, the strong overlap between genetic-diversity priorities and relatively low-cost portions of productive landscapes suggests that substantial gains in the representation of genetic diversity may be achievable without concentrating conservation expansion in the most economically valuable areas.

### Conservation implications and future directions

Taken together, our findings highlight clear opportunities for protected-area expansion and biodiversity conservation in the Italian Peninsula. First, conservation efforts should focus on strengthening protection in southern Italy, particularly along the Apennine regions linking existing protected areas from Matese to Aspromonte. Expanding the boundaries of existing protected areas where they are contiguous with priority sites could provide a relatively direct mechanism for closing some of the identified gaps. Similarly, priority areas already falling within Natura 2000 sites represent particularly interesting candidates for stronger protection, because a conservation framework is already in place and additional restrictions or management measures may therefore be more readily implemented than in currently unprotected land. Second, these spatial opportunities are accompanied by relatively low opportunity costs. This combination makes the identified areas particularly relevant in the context of future protected-area expansion: rather than choosing between conservation value and economic feasibility, our results identify locations where both objectives can potentially be pursued simultaneously. This is especially important given the large financial requirements associated with meeting global biodiversity targets and the persistent gap between conservation needs and available resources (McCarthy et al., 2012)

In conclusion, our study shows that expanding protected areas accounting for genetic diversity is an achievable conservation goal. The integration of economic cost data into spatial prioritization is particularly important in regions such as Europe and North America, where land use is highly fragmented and conservation actions must often balance ecological objectives with socioeconomic constraints. Our results demonstrate that it is possible to identify areas that simultaneously maximize conservation benefits and minimize economic costs. By strategically expanding the existing protected area network and leveraging cost-efficient conservation opportunities, it may be possible to safeguard the evolutionary potential of biodiversity through time in the face of ongoing global changes.

## Data availability statement

The datasets and codes used in this study are available in the DRYAD repository at the following link (to be populated after acceptance). Additional supporting information is provided in the Supplementary Material.

## Acknowledgements

We thank Alessandro Chiarucci for providing still unpublished spatial layers of existing protected areas (IUCN categories I–V) and Natura 2000 sites. Research project implemented under the National Recovery and Resilience Plan (NRRP), Mission 4 Component 2 Investment 1.4 - Call for tender No. 3138 of 16 December 2021, rectified by Decree n.3175 of 18 December 2021 of Italian Ministry of University and Research funded by the European Union - Next Generation EU. Project code CN_00000033, Concession Decree No. 1034 of 17 June 2022 adopted by the Italian Ministry of University and Research, CUP J83C22000860007, Project title “National Biodiversity Future Center - NBFC”.

## Author contributions

**Andrea Chiocchio**: Conceptualization (Lead), Investigation (Equal), Validation (Equal), Writing – original draft (Lead), Writing – review & editing (Equal). **Chiara Serafini**: Data curation (Lead), Formal analysis (Lead), Investigation (Equal), Writing – original draft (Equal), Writing – review & editing (Equal). **Nina Santostasi**: Data curation (Equal), Investigation (Equal), Writing – review & editing (Equal). **Roberta Bisconti**: Data curation (Equal), Investigation (Equal), Writing – review & editing (Equal). **Luigi Maiorano**: Conceptualization (Equal), Formal analysis (Lead), Investigation (Equal), Methodology (Lead), Validation (Equal), Supervision (Equal), Writing – review & editing (Equal). **Daniele Canestrelli**: Conceptualization (Equal), Funding acquisition (Lead), Investigation (Equal), Supervision (Equal), Writing – review & editing (Equal).

