## Supplementary tables and figures for "Hot, cheap, and fair: considering conservation value, costs and social impacts for genetic diversity in protected areas"

### Table of contents:



**Table S1:** Area of climate refugia and their corresponding conservation target for both nuclear genetic diversity hotspots (nDNA) and mitochondrial genetic diversity hotspots (mtDNA) according to socioeconomic scenarios 1-2.6 and 2-4.5.

**Table S2:** Area of the climate refugia already covered by Natura 2000 sites and/or protected areas according to socioeconomic scenarios 1-2.6 and 2-4.5.

**Figure S1:** Priority areas for climatic refugia of nDNA and mtDNA genetic diversity hotspots according to SSP 1-2.6.

**Figure S2:** Priority areas for climatic refugia of nDNA and mtDNA genetic diversity hotspots according to SSP 2-4.5.

**Figure S3-S24:** Climate refugia for mtDNA and nDNA hotspots of genetic diversity according to scenarios SSP 1-2.6, SSP 2-4.5, SSP 5-8.5.

***Table S1**:* Area of climate refugia and their corresponding conservation target for both nuclear genetic diversity hotspots (nDNA) and mitochondrial genetic diversity hotspots (mtDNA) according to socioeconomic scenarios 1-2.6 and 2-4.5.

| | ***SSP 1-2.6*** | | | | ***SSP 2-4.5*** | | | |
|---|---|---|---|---|---|---|---|---|
| | ***Area of the climate refugia*** **($km^2$)** | | ***Target of protection*** | | ***Area of the climate refugia*** **($km^2$)** | | ***Target of protection*** | |
| ***Lineages*** | ***nDNA*** | ***mtDNA*** | ***nDNA*** | ***mtDNA*** | ***nDNA*** | ***mtDNA*** | ***nDNA*** | ***mtDNA*** |
| *Bombina pachypus* | 3234 | 2638 | 30% | 40% | 3049 | 2478 | 30% | 45% |
| *Bufo bufo C* | 621 | 1004 | 97% | 86% | 19 | 21 | 100% | 100% |
| *Bufo bufo S* | 960 | 2035 | 87% | 57% | 350 | 456 | 100% | 100% |
| *Hyla intermedia N* | 365 | 5689 | 100% | 30% | 365 | 5684 | 100% | 30% |
| *Hyla intermedia S* | 158 | 1007 | 100% | 86% | 34 | 13 | 100% | 100% |
| *Lissotriton italicus N* | 438 | 687 | 100% | 95% | 271 | 203 | 100% | 100% |
| *Lissotriton italicus S* | 55 | 11 | 00% | 100% | 35 | 1 | 100% | 100% |
| *Lissotriton vulgaris meridionalis* | NA | 3548 | NA | 30% | NA | 3234 | NA | 30% |
| *Myodes glareolus* | 2886 | 1637 | 33% | 68% | 1255 | 663 | 79% | 95% |
| *Podarcis muralis* | NA | 1670 | NA | 67% | NA | 1649 | NA | 68% |
| *Podarcis siculus* | 2727 | 5783 | 38% | 30% | 2638 | 5783 | 40% | 30% |
| *Rana dalmatina* | 712 | 291 | 94% | 100% | 588 | 171 | 98% | 100% |
| *Rana italica* | 6908 | 2099 | 30% | 55% | 2381 | 2097 | 47% | 55% |
| *Rana latastei* | NA | 2362 | NA | 48% | NA | 2134 | NA | 54% |
| *Salamandra salamandra* | 6444 | 554 | 30% | 98% | 3743 | 288 | 30% | 100% |
| *Salamandrina perspicillata* | 1119 | 435 | 83% | 100% | 865 | 3 | 90% | 100% |
| *Salamandrina terdigitata* | 957 | 537 | 87% | 99% | 862 | 110 | 90% | 100% |
| *Sciurus meridionalis* | 1727 | 1259 | 66% | 79% | 1337 | 1097 | 77% | 83% |
| *Talpa romana* | 4907 | 647 | 30% | 96% | 4907 | 637 | 30% | 96% |
| *Testudo hermanni* | 969 | 2323 | 87% | 49% | 761 | 1427 | 93% | 74% |
| *Triturus carnifex N* | 995 | 1442 | 86% | 74% | 662 | 494 | 95% | 100% |
| *Triturus carnifex S* | 138 | 122 | 100% | 100% | 9 | 1 | 100% | 100% |

**Table S2:** Area of the climate refugia already covered by Natura 2000 sites and/or protected areas according to socioeconomic scenarios 1-2.6 and 2-4.5.

| | ***SSP 1-2.6*** | | | | | | | | | | ***SSP 2-4.5*** | | | | | | | | | |
|---|---|---|---|---|---|---|---|---|---|---|---|---|---|---|---|---|---|---|---|---|
| | ***Inside protected areas*** | | | | ***Inside Natura 2000 network*** | | | | ***Total coverage*** | | ***Inside protected areas*** | | | | ***Inside Natura 2000 network*** | | | | ***Total coverage*** | |
| | ***Area*** | | ***Coverage (%)*** | | ***Area*** | | ***Coverage*** | | | | ***Area*** | | ***Coverage (%)*** | | ***Area*** | | ***Coverage (%)*** | | | |
| ***Lineages*** | ***nDNA*** | ***mtDNA*** | ***nDNA*** | ***mtDNA*** | ***nDNA*** | ***mtDNA*** | ***nDNA*** | ***mtDNA*** | ***nDNA*** | ***mtDNA*** | ***nDNA*** | ***mtDNA*** | ***nDNA*** | ***mtDNA*** | ***nDNA*** | ***mtDNA*** | ***nDNA*** | ***mtDNA*** | ***nDNA*** | ***mtDNA*** |
| *Bombina pachypus* | 828 | 540 | 26 | 20 | 229 | 157 | 7 | 6 | 33 | 26 | 825 | 540 | 27 | 22 | 216 | 146 | 7 | 6 | 34 | 28 |
| *Bufo bufo C* | 73 | 128 | 12 | 13 | 56 | 50 | 9 | 19 | 21 | 18 | 4 | 150 | 25 | 85 | 7 | 3 | 42 | 15 | 67 | 100 |
| *Bufo bufo S* | 347 | 419 | 37 | 21 | 196 | 383 | 21 | 5 | 58 | 40 | 129 | 17 | 38 | 34 | 58 | 116 | 17 | 26 | 55 | 60 |
| *Hyla intermedia N* | 30 | 128 | 8 | 2 | 54 | 675 | 15 | 12 | 23 | 14 | 30 | 128 | 8 | 2 | 54 | 672 | 15 | 12 | 23 | 14 |
| *Hyla intermedia S* | 0 | 3 | 0 | 0 | 0 | 57 | 0 | 6 | 0 | 6 | 0 | 0 | 0 | 0 | 0 | 2 | 0 | 16 | 0 | 16 |
| *Lissotriton italicus N* | 190 | 231 | 45 | 34 | 4 | 19 | 1 | 3 | 46 | 37 | 168 | 58 | 61 | 30 | 4 | 11 | 1 | 6 | 62 | 36 |
| *Lissotriton italicus S* | 0 | 0 | 0 | 0 | 0 | 0 | 0 | 0 | 0 | 0 | 0 | 0 | 0 | 0 | 0 | 0 | 0 | 0 | 0 | 0 |
| *Lissotriton vulgaris meridionalis* | NA | 397 | NA | 11 | NA | 89 | NA | 3 | NA | 14 | NA | 394 | NA | 12 | NA | 77 | NA | 2 | NA | 14 |
| *Myodes glareolus* | 1138 | 739 | 39 | 45 | 72 | 121 | 2 | 7 | 41 | 52 | 409 | 290 | 34 | 45 | 21 | 94 | 2 | 15 | 36 | 60 |
| *Podarcis muralis* | NA | 727 | NA | 44 | NA | 157 | NA | 9 | NA | 53 | NA | 728 | NA | 44 | NA | 149 | NA | 9 | NA | 53 |
| *Podarcis siculus* | 106 | 270 | 4 | 5 | 220 | 272 | 8 | 5 | 12 | 10 | 106 | 270 | 4 | 5 | 217 | 272 | 8 | 5 | 12 | 10 |
| *Rana dalmatina* | 326 | 36 | 46 | 12 | 25 | 4 | 4 | 1 | 50 | 13 | 309 | 5 | 53 | 3 | 22 | 1 | 4 | 1 | 57 | 4 |
| *Rana italica* | 2160 | 581 | 31 | 28 | 554 | 199 | 8 | 10 | 39 | 38 | 581 | 572 | 25 | 28 | 98 | 196 | 4 | 10 | 29 | 38 |
| *Rana latastei* | NA | 142 | NA | 6 | NA | 247 | NA | 11 | NA | 17 | NA | 92 | NA | 4 | NA | 91 | NA | 4 | NA | 8 |
| *Salamandra salamandra* | 693 | 440 | 11 | 80 | 880 | 75 | 14 | 14 | 25 | 94 | 583 | 261 | 15 | 93 | 616 | 21 | 16 | 7 | 31 | 100 |
| *Salamandrina perspicillata* | 162 | 34 | 15 | 8 | 110 | 12 | 10 | 3 | 25 | 11 | 88 | 2 | 10 | 73 | 70 | 0 | 8 | 0 | 18 | 73 |
| *Salamandrina terdigitata* | 226 | 296 | 23 | 56 | 14 | 95 | 2 | 18 | 25 | 74 | 218 | 76 | 26 | 75 | 12 | 13 | 1 | 13 | 27 | 88 |
| *Sciurus meridionalis* | 1068 | 674 | 62 | 54 | 90 | 90 | 5 | 7 | 67 | 61 | 851 | 600 | 63 | 55 | 43 | 67 | 3 | 6 | 66 | 61 |
| *Talpa romana* | 505 | 87 | 10 | 14 | 239 | 121 | 5 | 19 | 15 | 33 | 505 | 81 | 10 | 13 | 239 | 121 | 5 | 19 | 15 | 32 |
| *Testudo hermanni* | 147 | 143 | 15 | 6 | 73 | 504 | 8 | 22 | 23 | 28 | 141 | 112 | 19 | 8 | 68 | 219 | 9 | 15 | 28 | 23 |
| *Triturus carnifex N* | 0 | 21 | 0 | 18 | 8 | 66 | 4 | 5 | 1 | 6 | 0 | 2 | 0 | 0 | 4 | 7 | 1 | 2 | 1 | 2 |
| *Triturus carnifex S* | 72 | 10 | 54 | 8 | 5 | 23 | 8 | 20 | 58 | 28 | 7 | 10 | 91 | 8 | 1 | 23 | 9 | 20 | 100 | 28 |

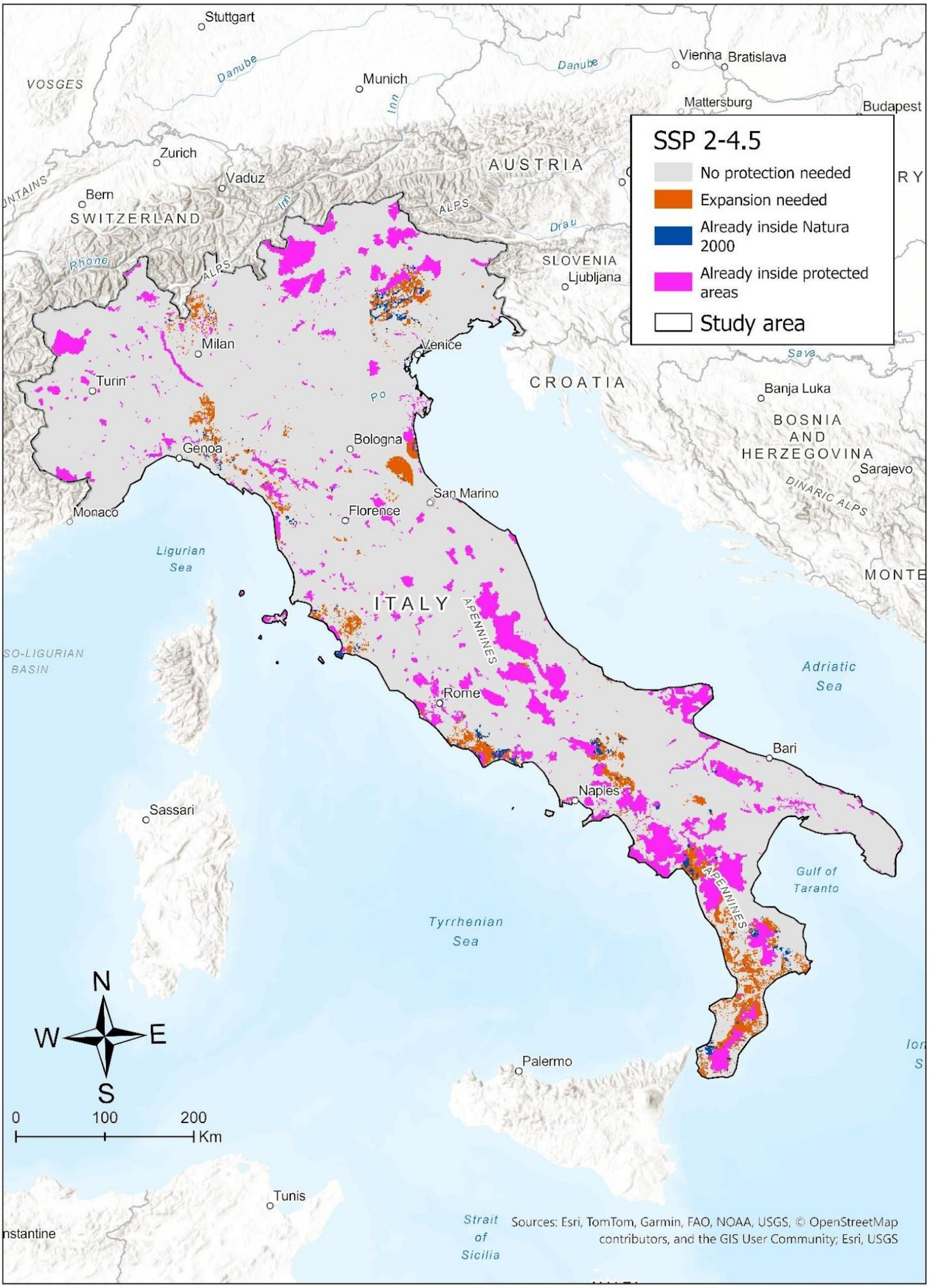


**Figure S1:** Priority areas for climatic refugia of nDNA and mtDNA genetic diversity hotspots according to SSP 1-2.6.

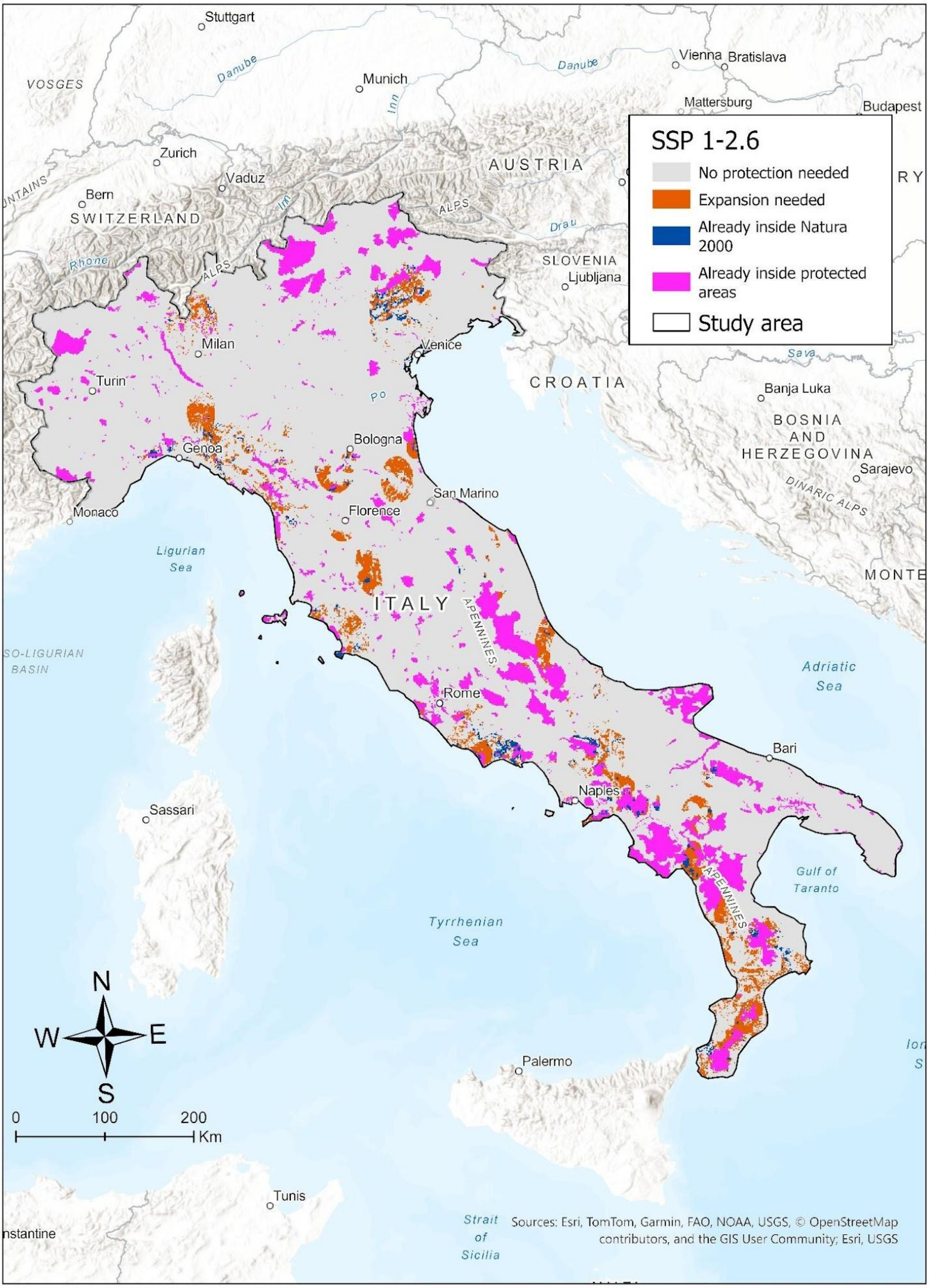


**Figure S1:** Priority areas for climatic refugia of nDNA and mtDNA genetic diversity hotspots according to SSP 1-2.6

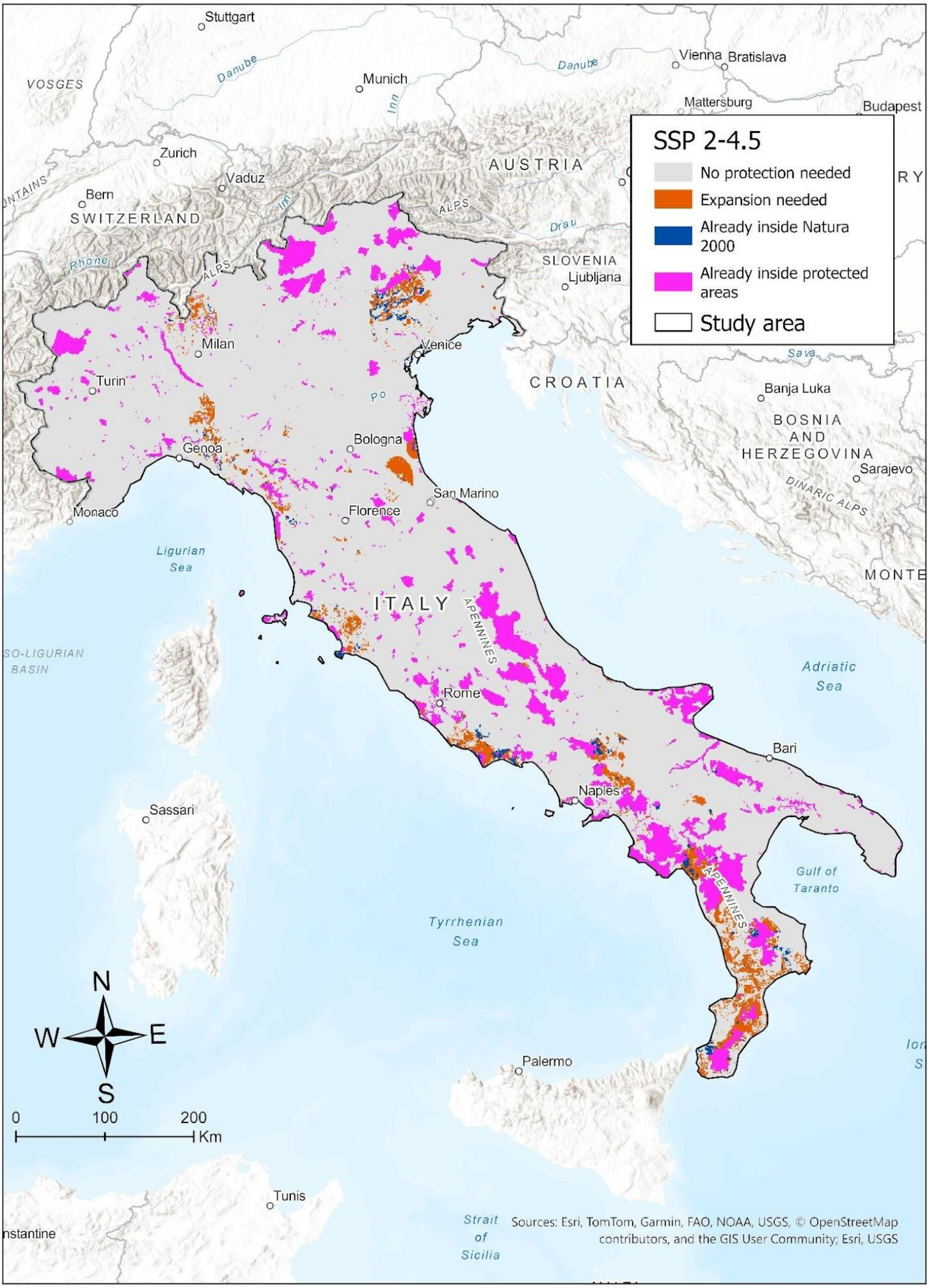


**Figure S2:** Priority areas for climatic refugia of nDNA and mtDNA genetic diversity hotspots according to SSP 2-4.5.

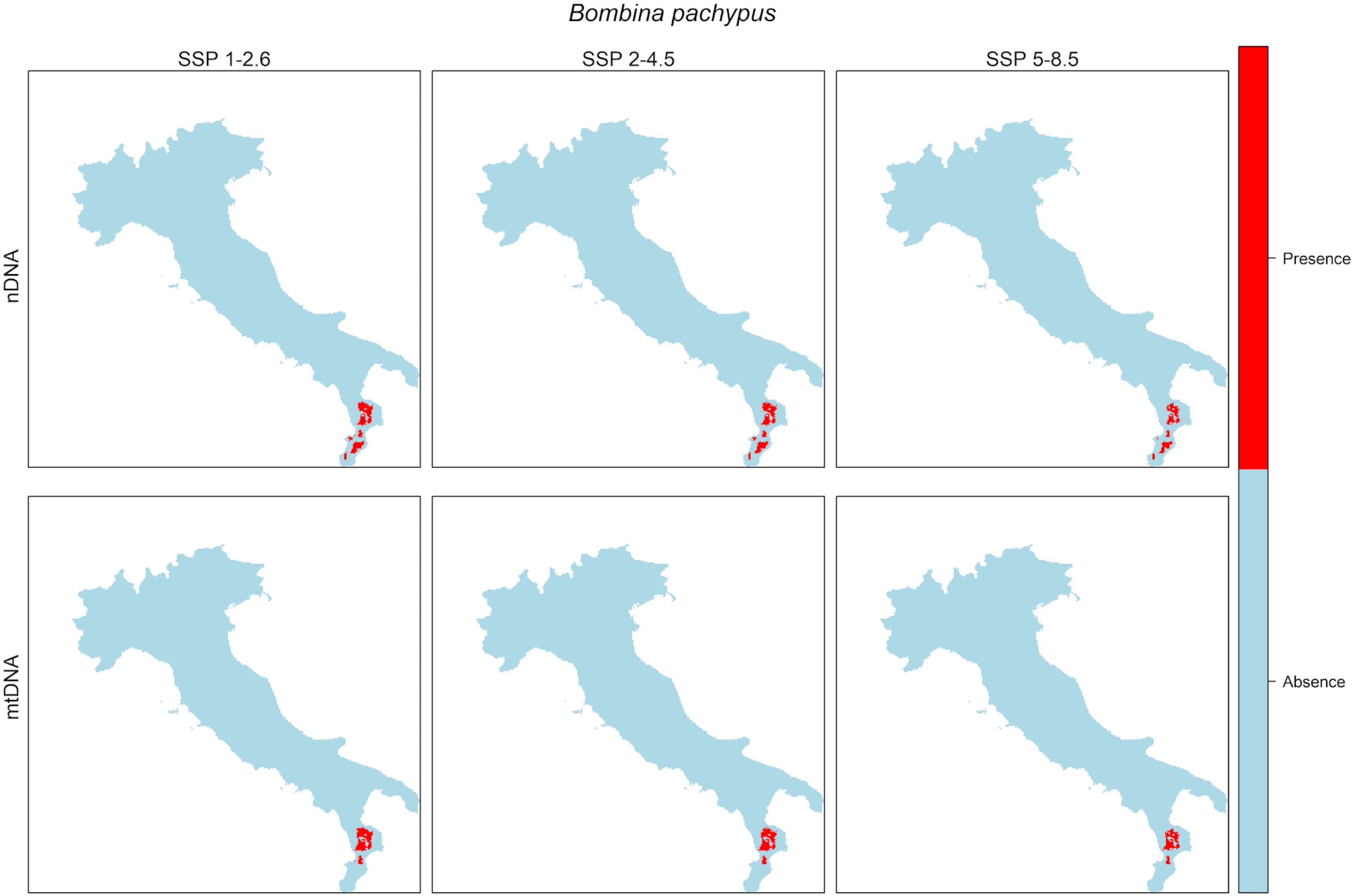


**Figure S3**: Climate refugia for mtDNA and nDNA hotspots of genetic diversity according to scenarios SSP 1-2.6, SSP 2-4.5, SSP 5-8.5 for *Bombina pachypus*.

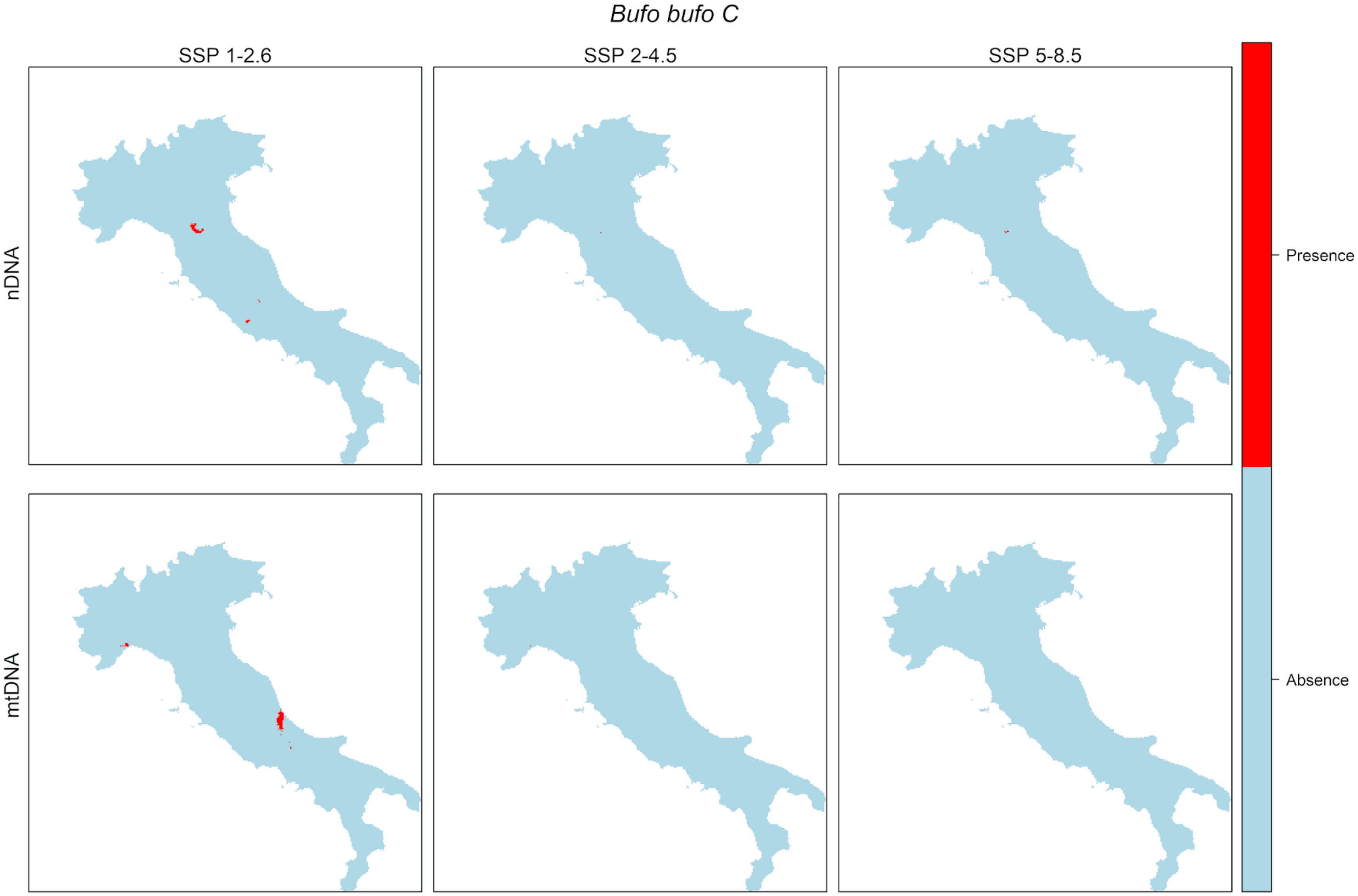


**Figure S4**: Climate refugia for mtDNA and nDNA hotspots of genetic diversity according to scenarios SSP 1-2.6, SSP 2-4.5, SSP 5-8.5 for *Bufo bufo C*.

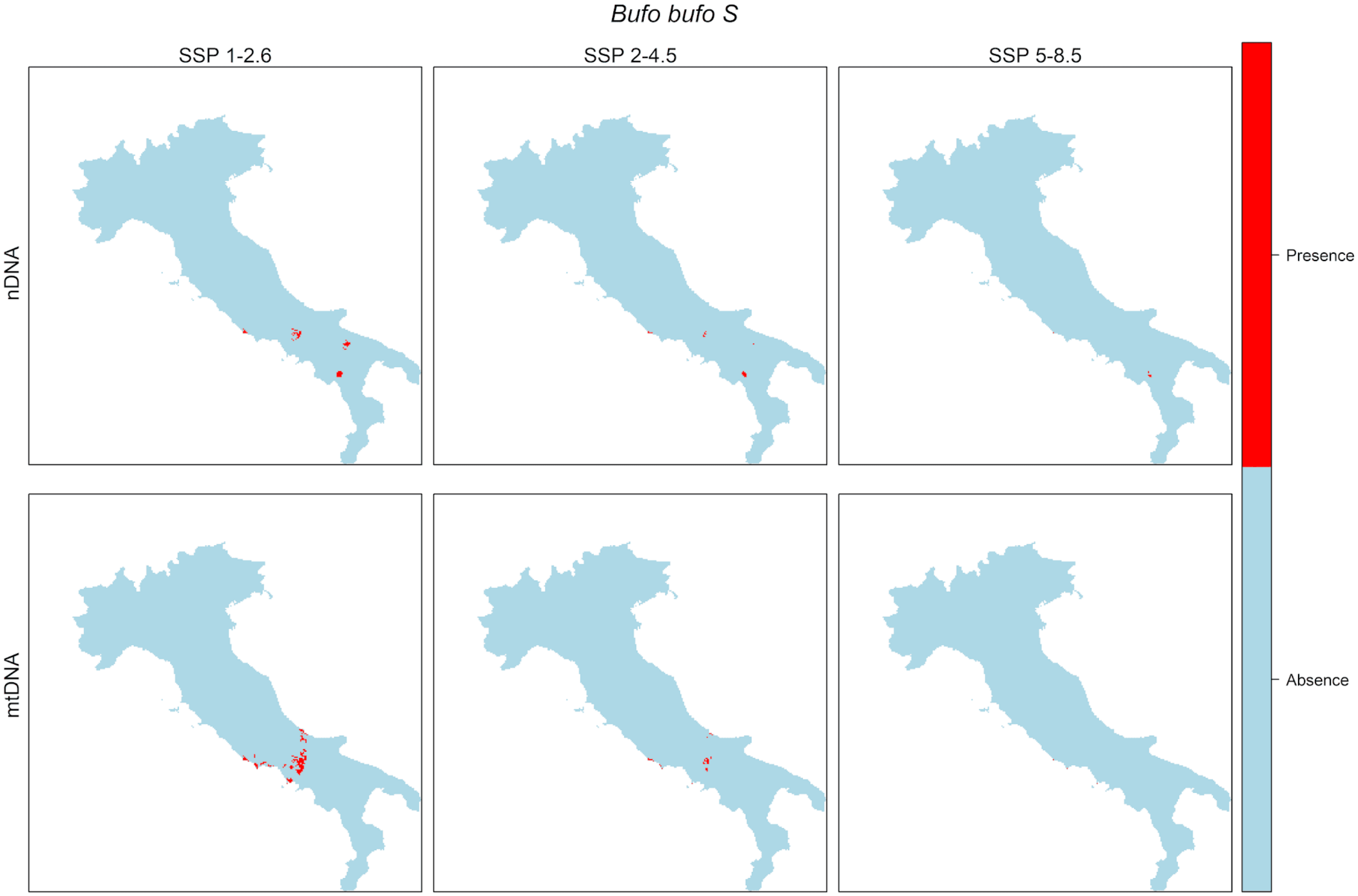


**Figure S5:** Climate refugia for mtDNA and nDNA hotspots of genetic diversity according to scenarios SSP 1-2.6, SSP 2-4.5, SSP 5-8.5 for *Bufo bufo S*.

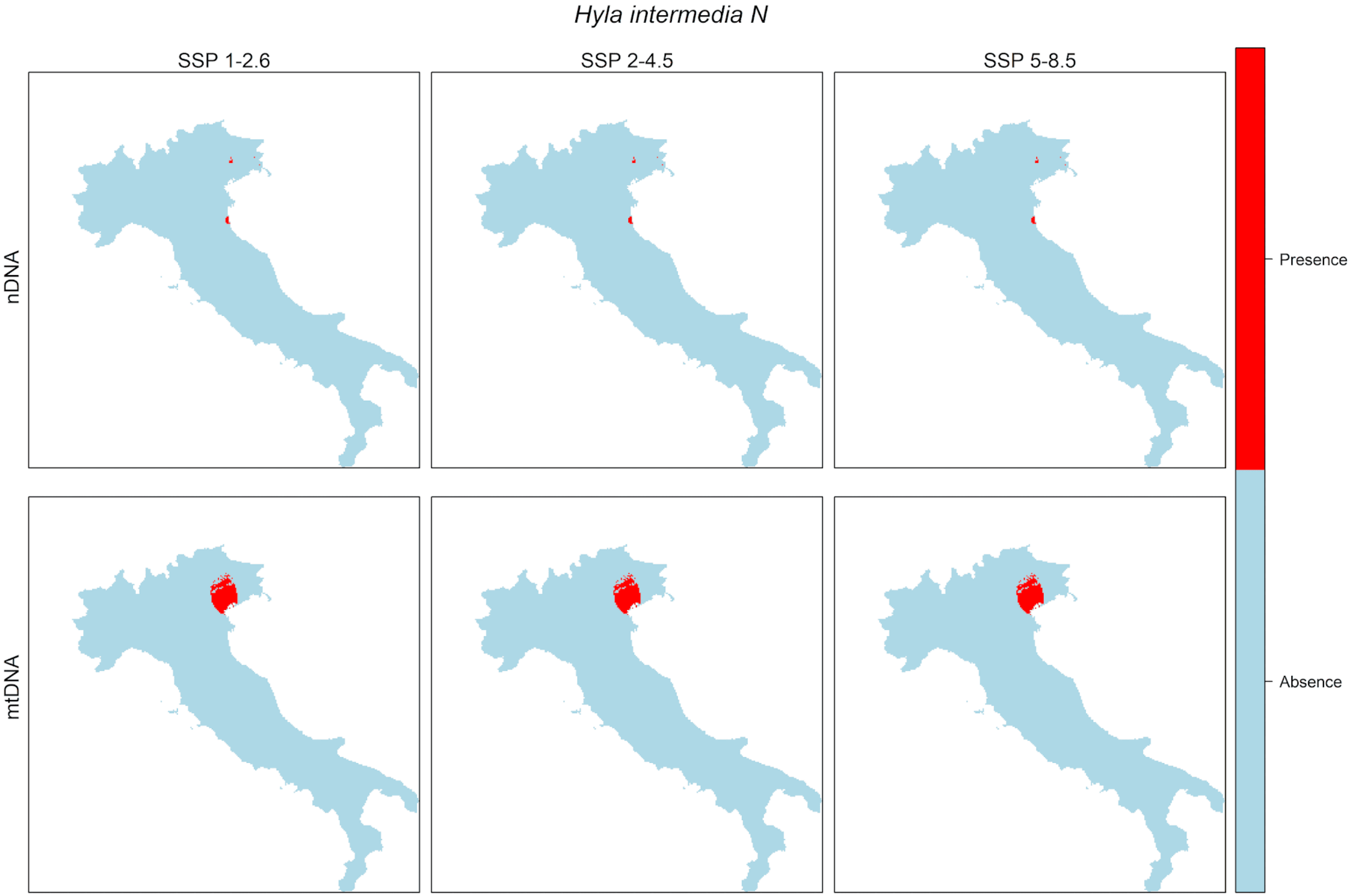


**Figure S6:** Climate refugia for mtDNA and nDNA hotspots of genetic diversity according to scenarios SSP 1-2.6, SSP 2-4.5, SSP 5-8.5 for *Hyla intermedia N*.

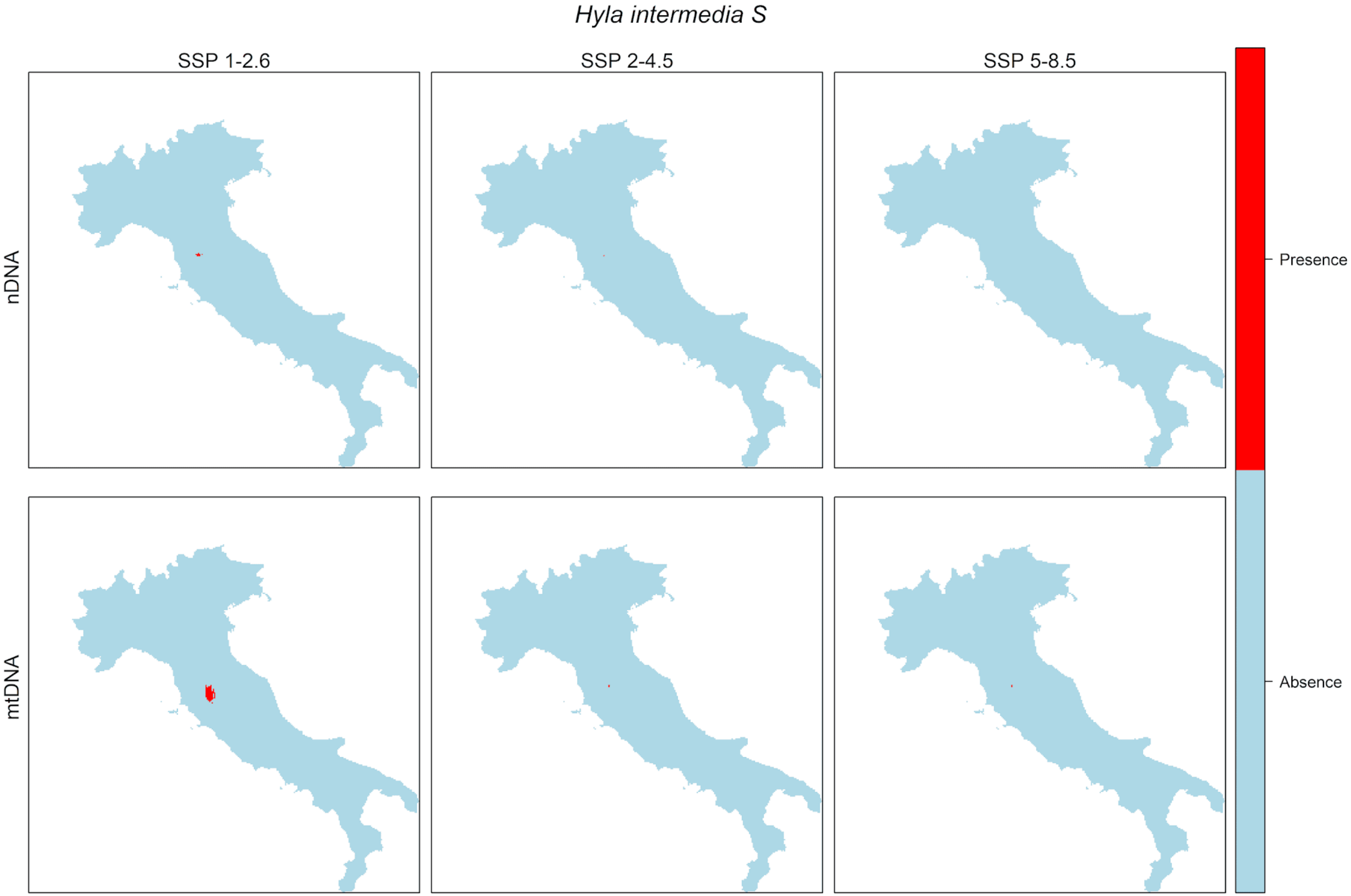


***Figure S7:*** *Climate refugia for mtDNA and nDNA hotspots of genetic diversity according to scenarios SSP 1-2.6, SSP 2-4.5, SSP 5-8.5 for* Hyla intermedia S.

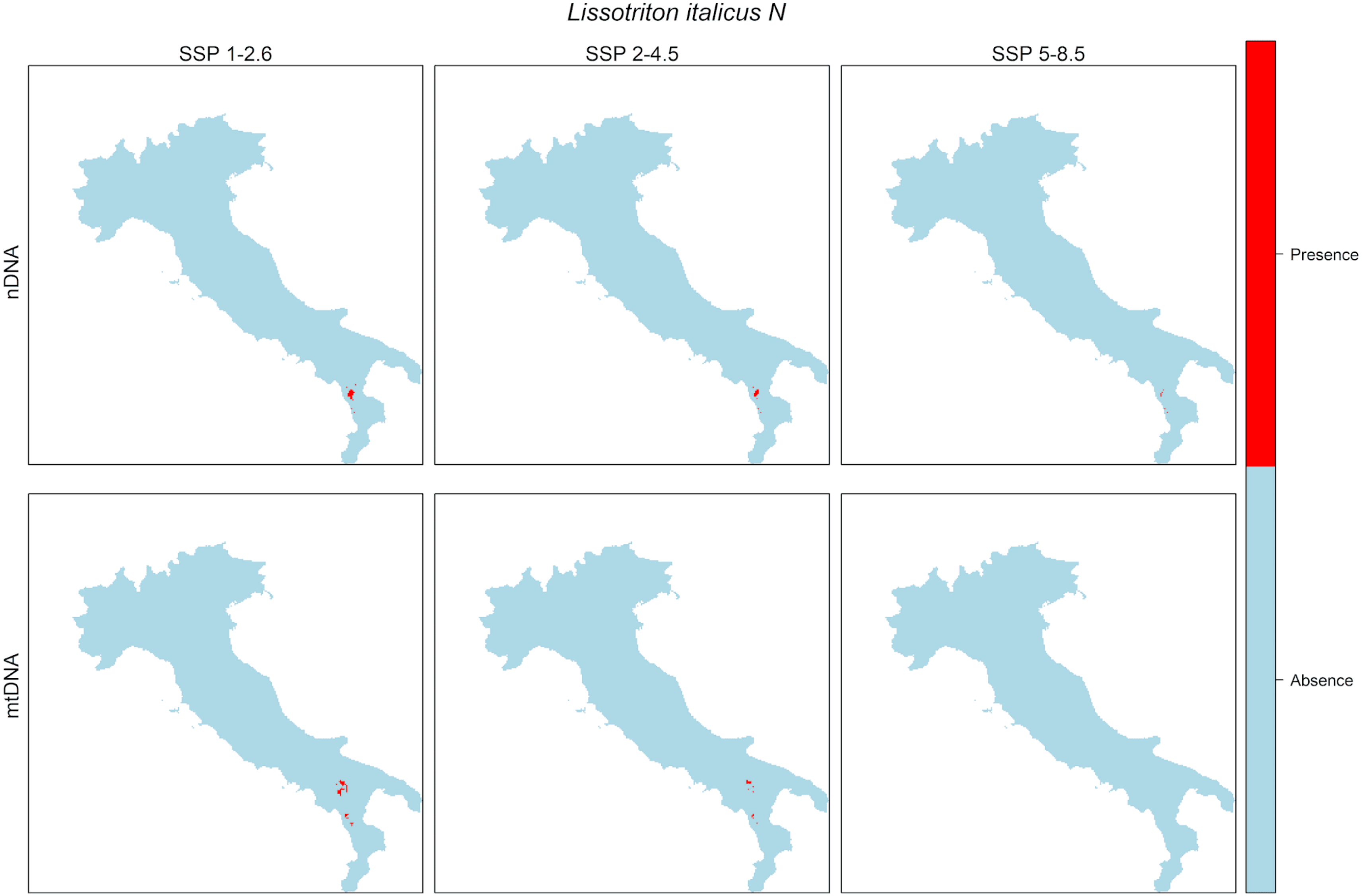



***Figure S8:*** *Climate refugia for mtDNA and nDNA hotspots of genetic diversity according to scenarios SSP 1-2.6, SSP 2-4.5, SSP 5-8.5 for* Lissotriton italicus N.

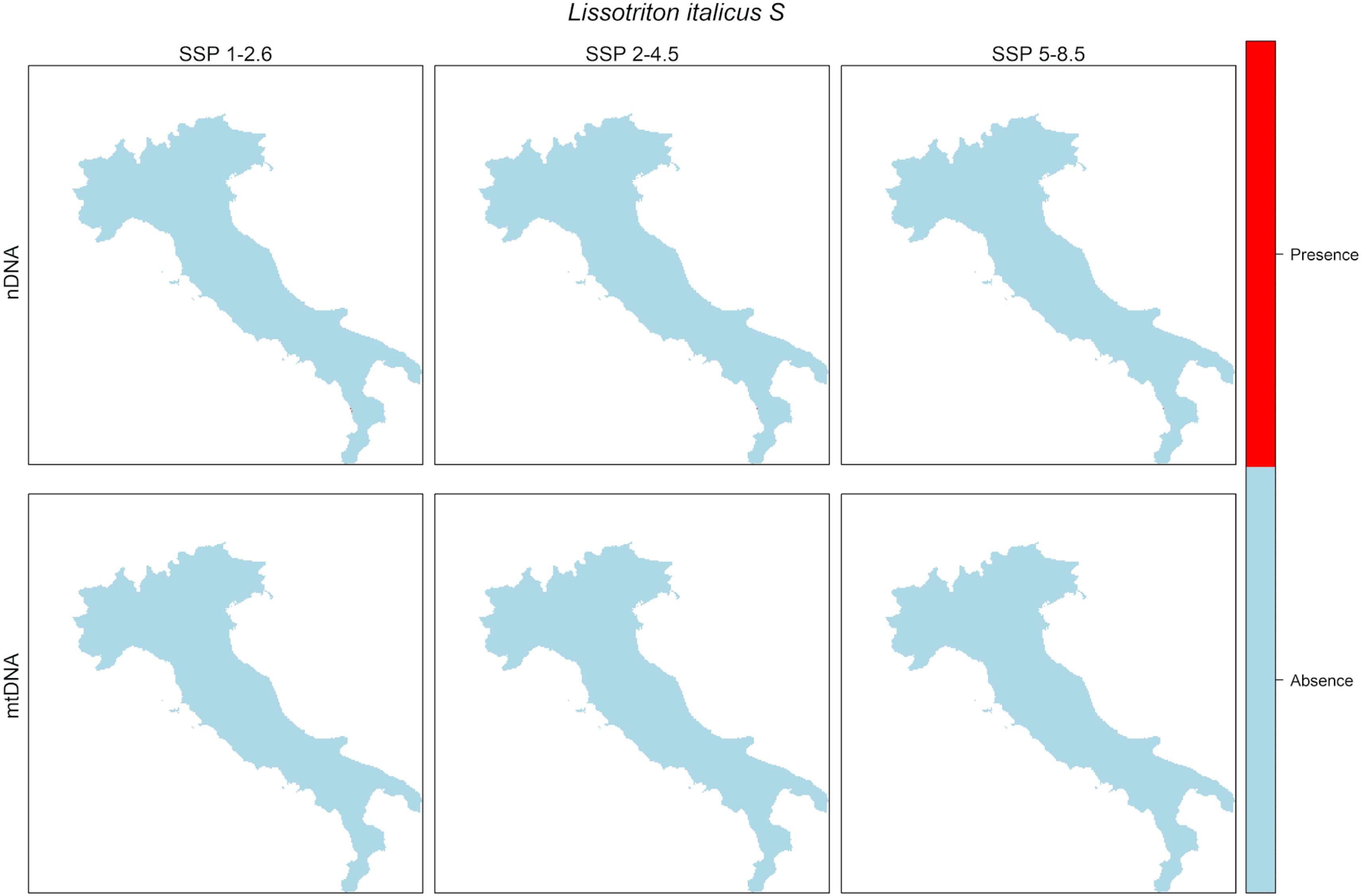


***Figure S9:*** *Climate refugia for mtDNA and nDNA hotspots of genetic diversity according to scenarios SSP 1-2.6, SSP 2-4.5, SSP 5-8.5 for* Lissotriton italicus S.

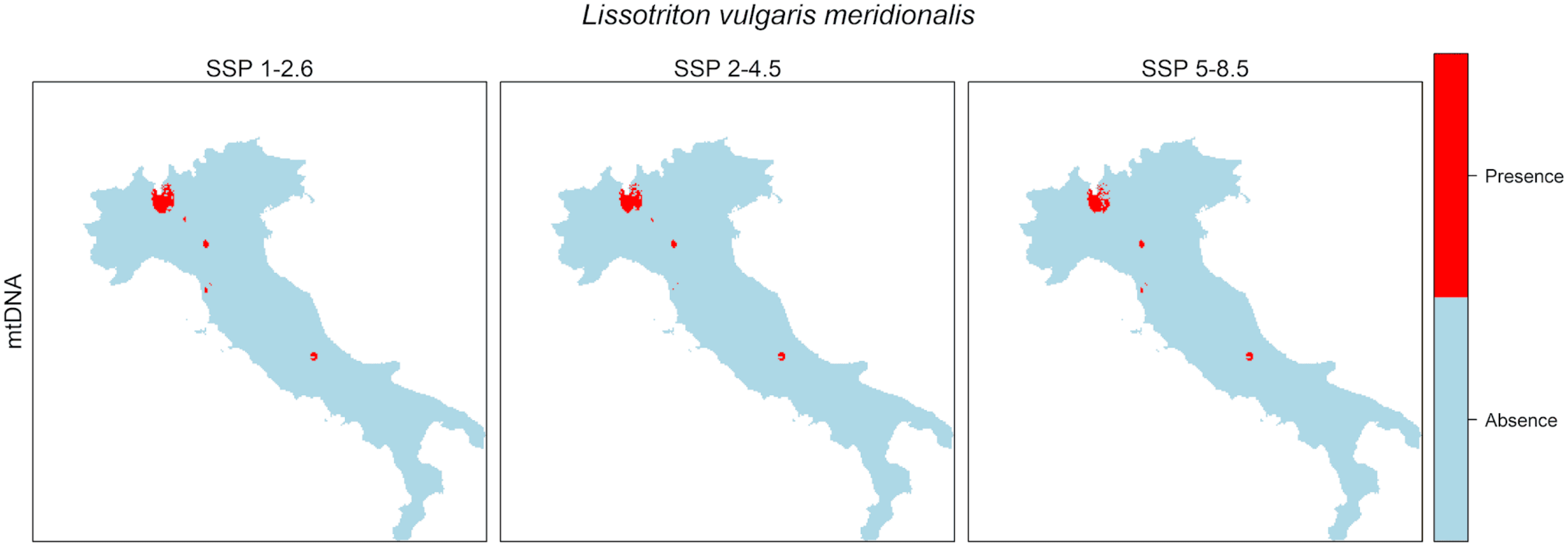


***Figure S10:*** *Climate refugia for mtDNA hotspots of genetic diversity according to scenarios SSP 1-2.6, SSP 2-4.5, SSP 5-8.5 for* Lissotriton vulgaris meridionalis.

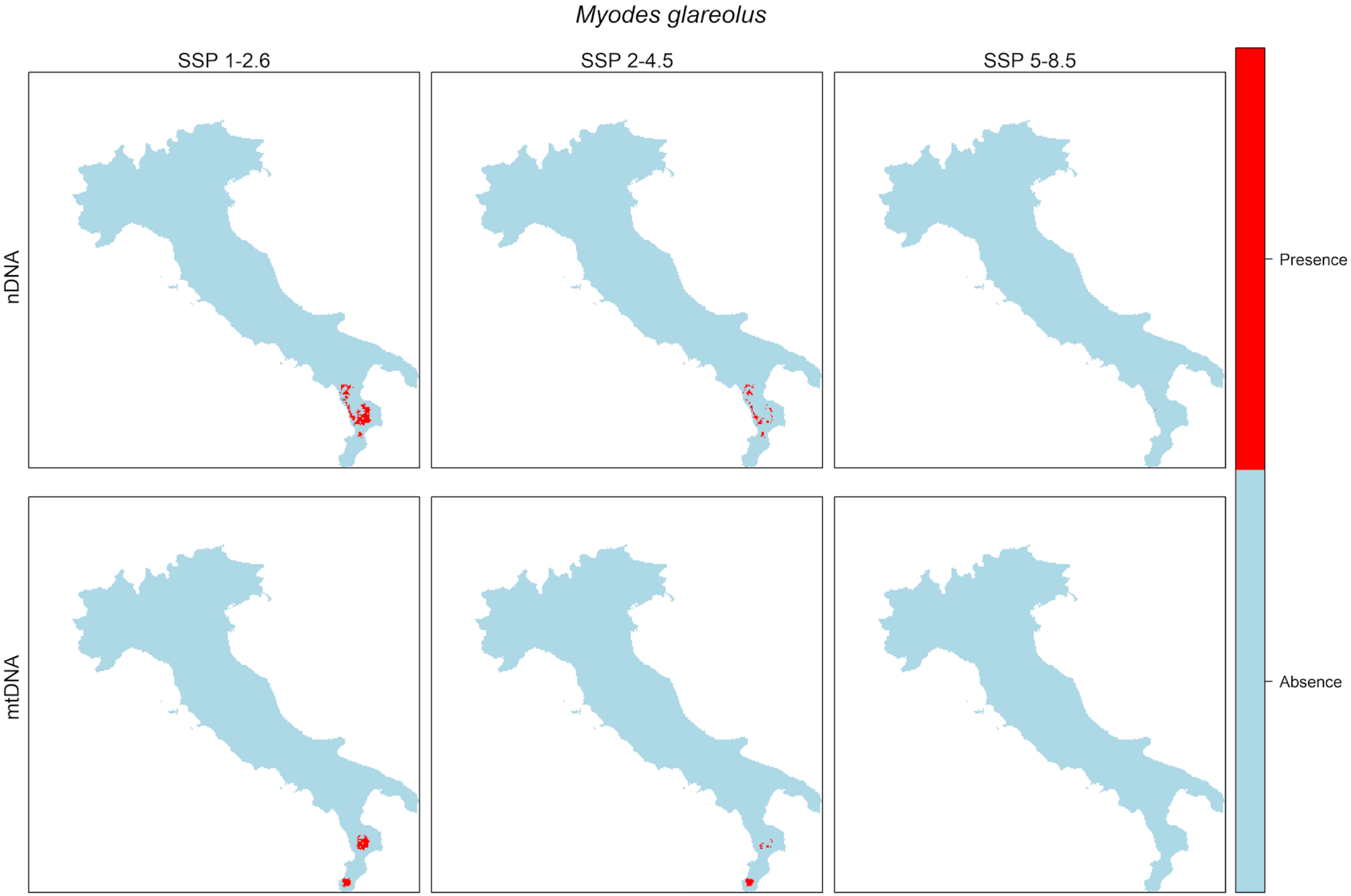


***Figure S11:*** *Climate refugia for mtDNA and nDNA hotspots of genetic diversity according to scenarios SSP 1-2.6, SSP 2-4.5, SSP 5-8.5 for* Myodes glareolus.

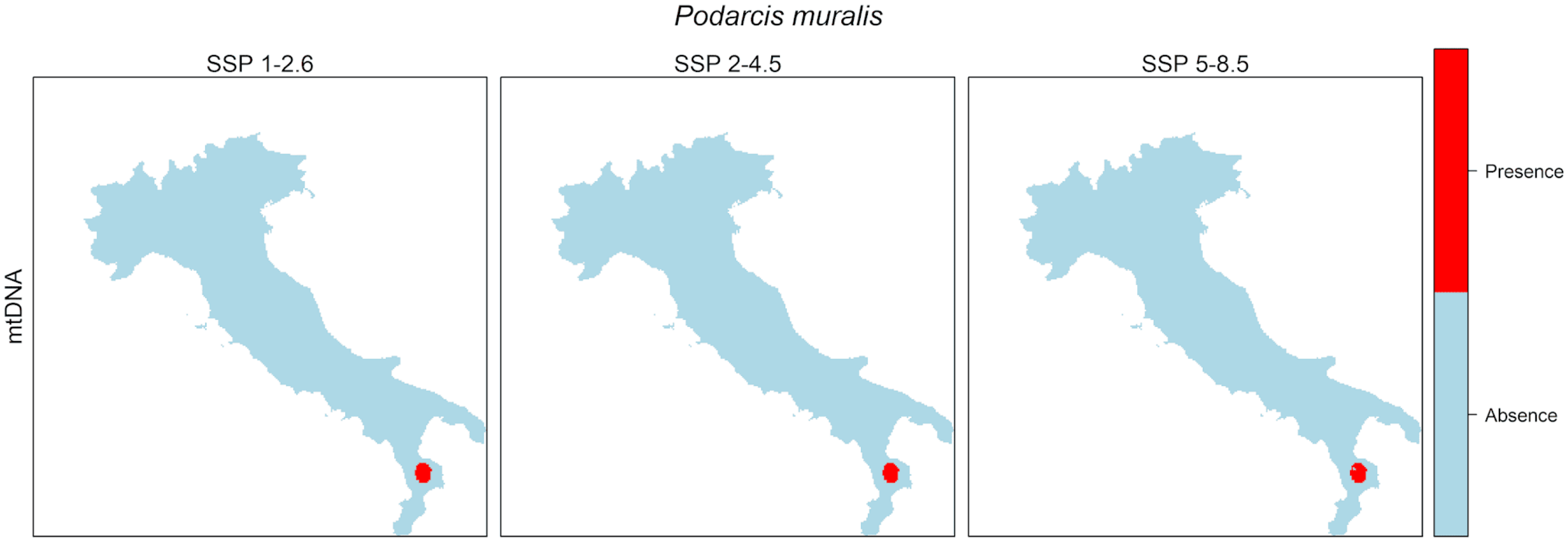


***Figure S12:*** *Climate refugia for mtDNA hotspots of genetic diversity according to scenarios SSP 1-2.6, SSP 2-4.5, SSP 5-8.5 for* Podarcis muralis.

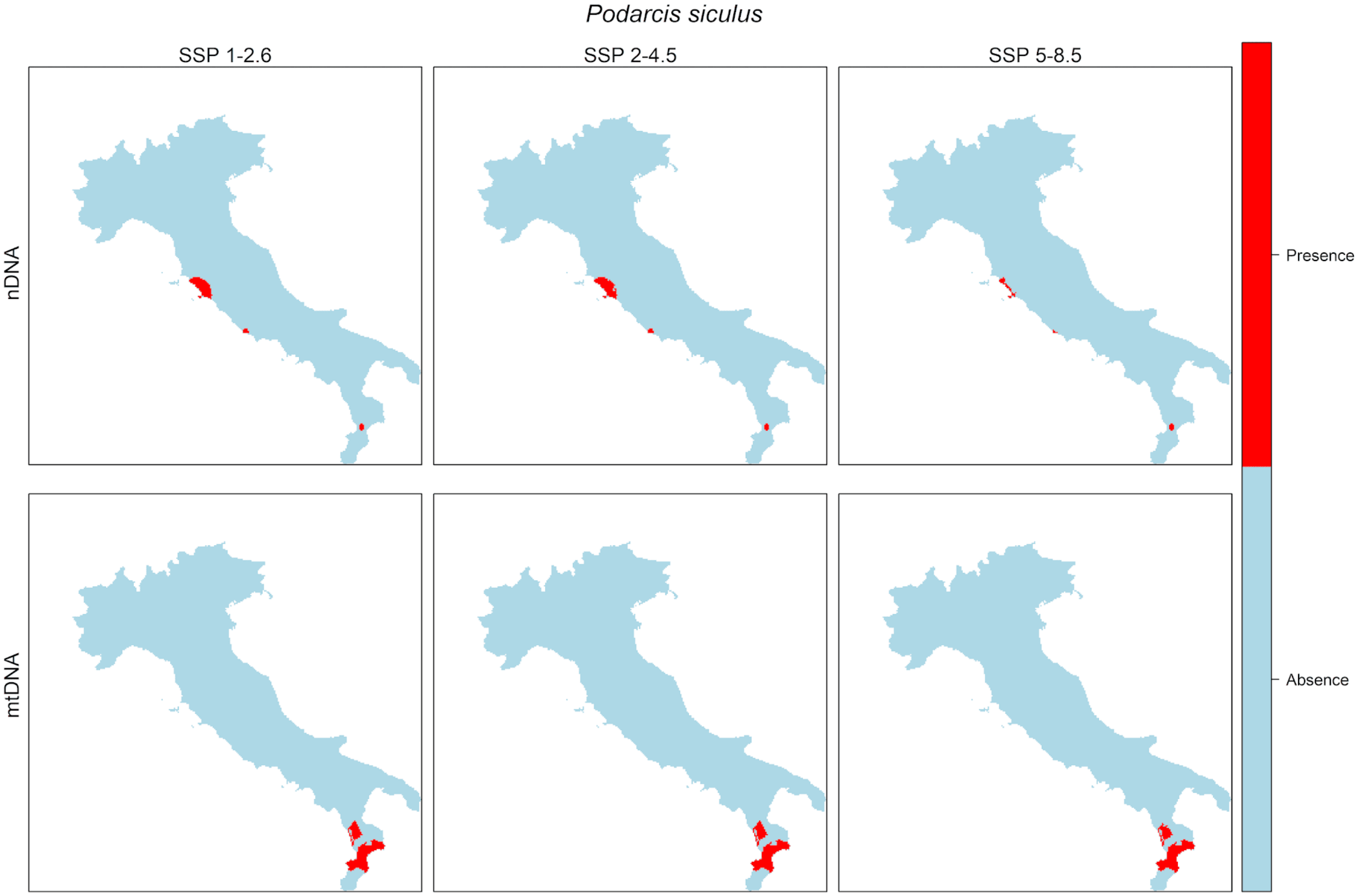


***Figure S13:*** *Climate refugia for mtDNA and nDNA hotspots of genetic diversity according to scenarios SSP 1-2.6, SSP 2-4.5, SSP 5-8.5 for* Podarcis siculus.

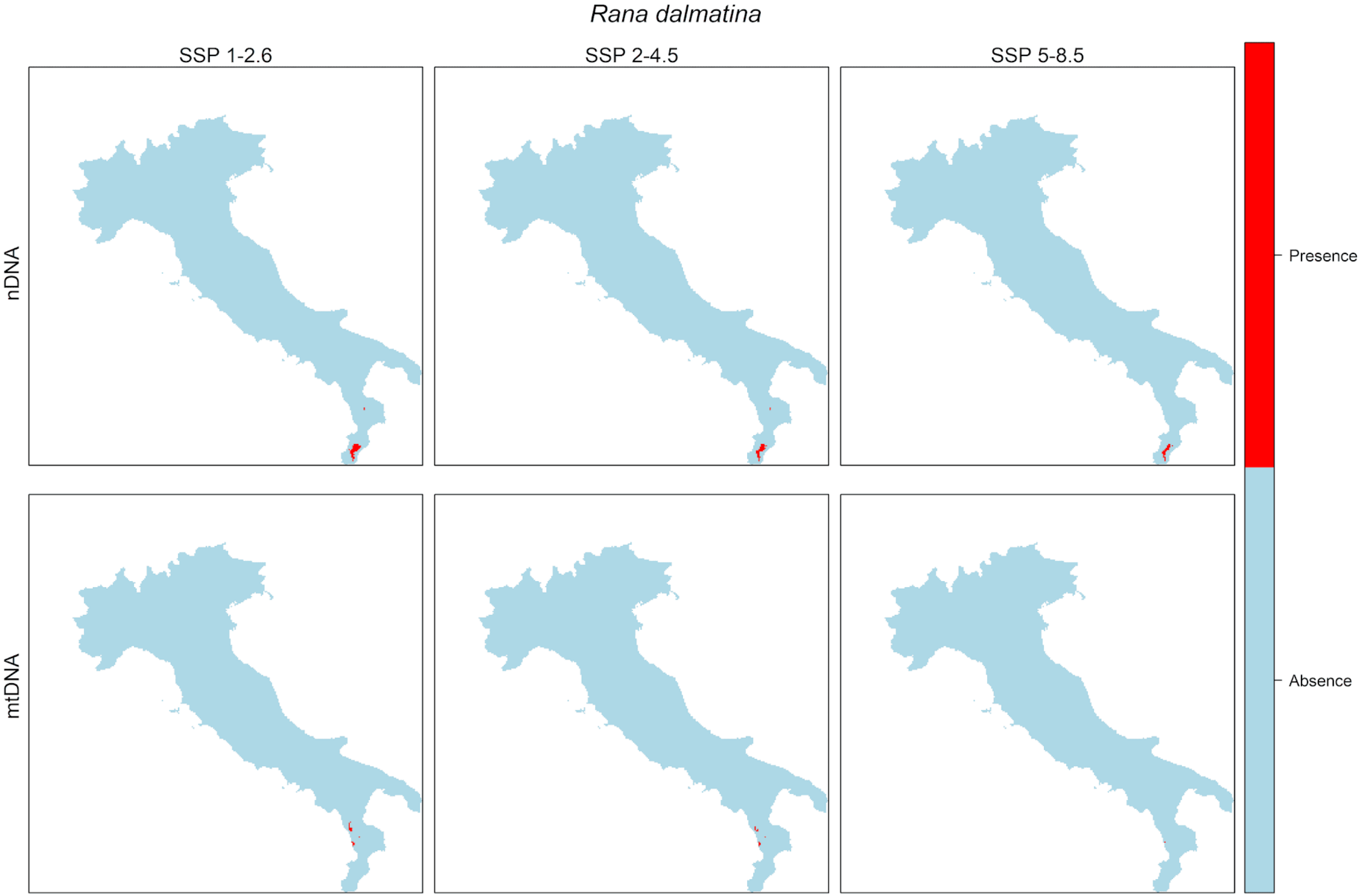


***Figure S14:*** *Climate refugia for mtDNA and nDNA hotspots of genetic diversity according to scenarios SSP 1-2.6, SSP 2-4.5, SSP 5-8.5 for Rana dalmatina.*

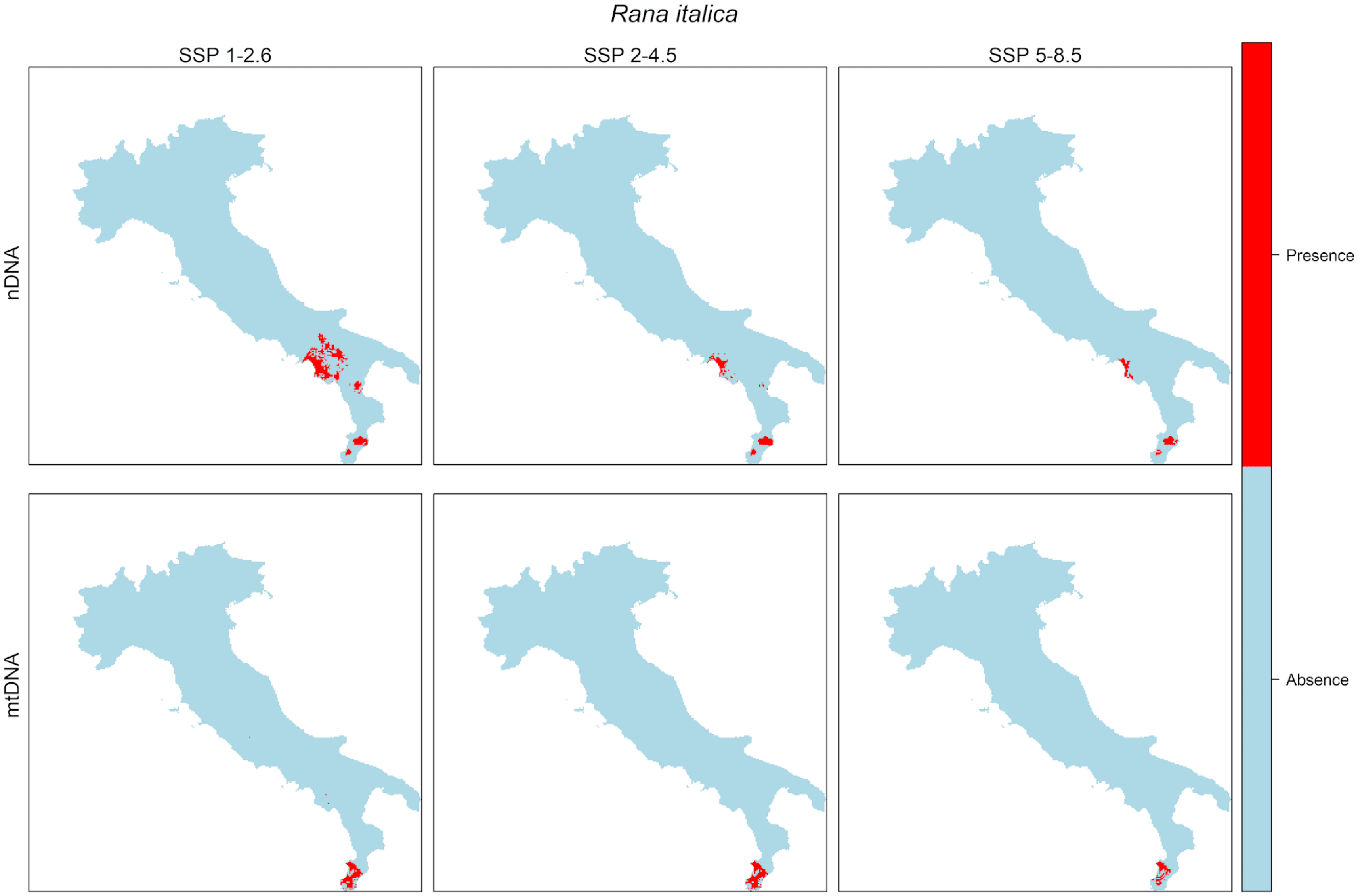


***Figure S15:*** *Climate refugia for mtDNA and nDNA hotspots of genetic diversity according to scenarios SSP 1-2.6, SSP 2-4.5, SSP 5-8.5 for* Rana italica.

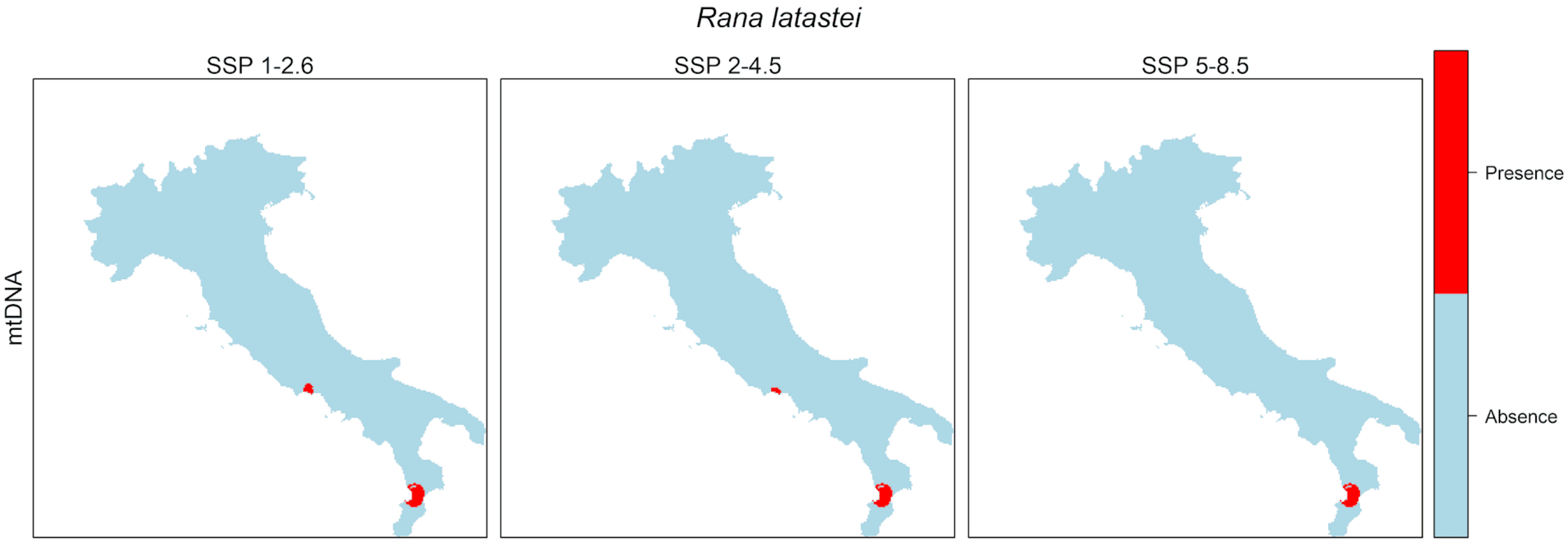


***Figure S16:*** *Climate refugia for mtDNA hotspots of genetic diversity according to scenarios SSP 1-2.6, SSP 2-4.5, SSP 5-8.5 for* Rana latastei.

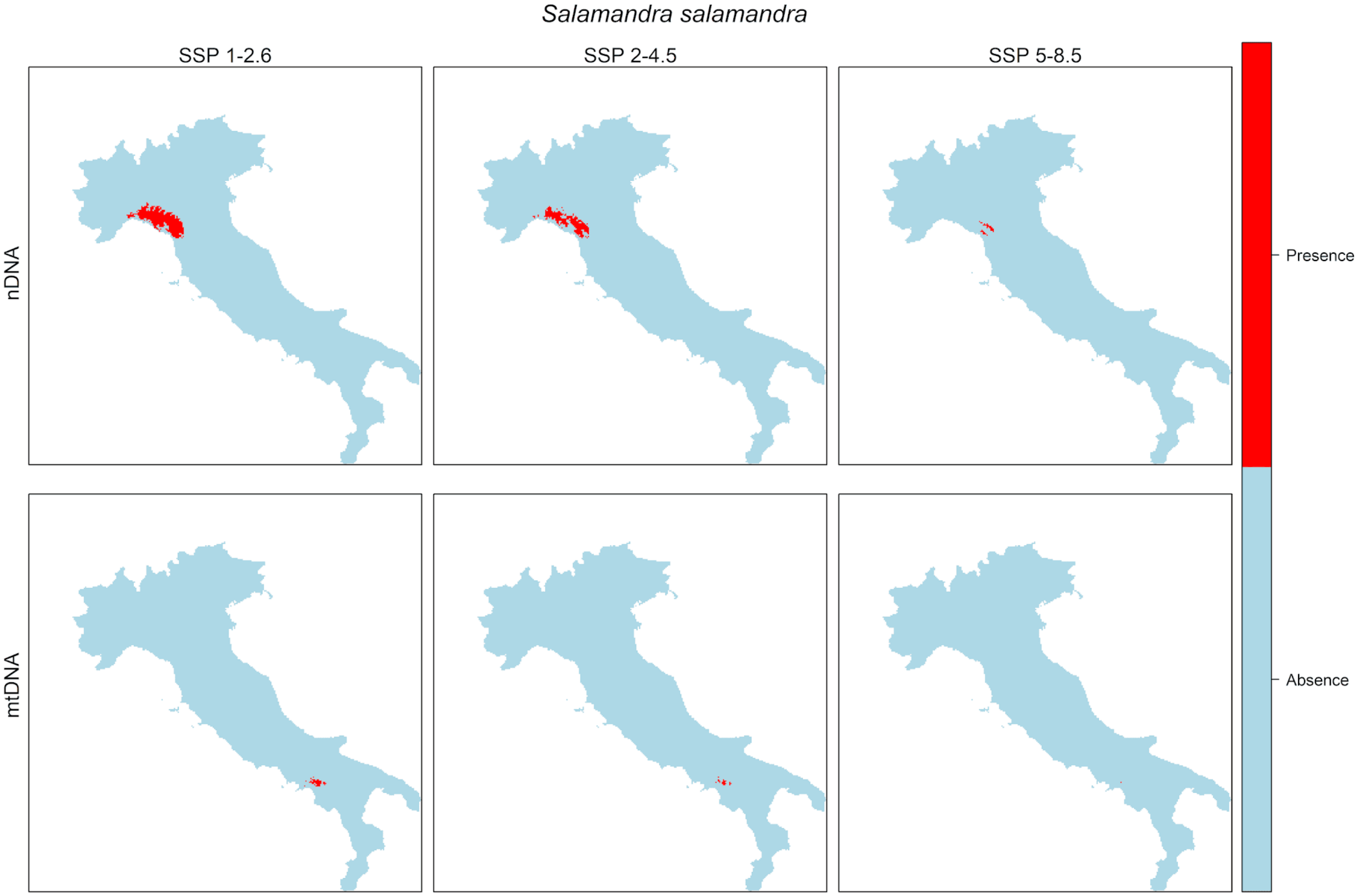


***Figure S17:*** *Climate refugia for mtDNA and nDNA hotspots of genetic diversity according to scenarios SSP 1-2.6, SSP 2-4.5, SSP 5-8.5 for* Salamandra Salamandra.

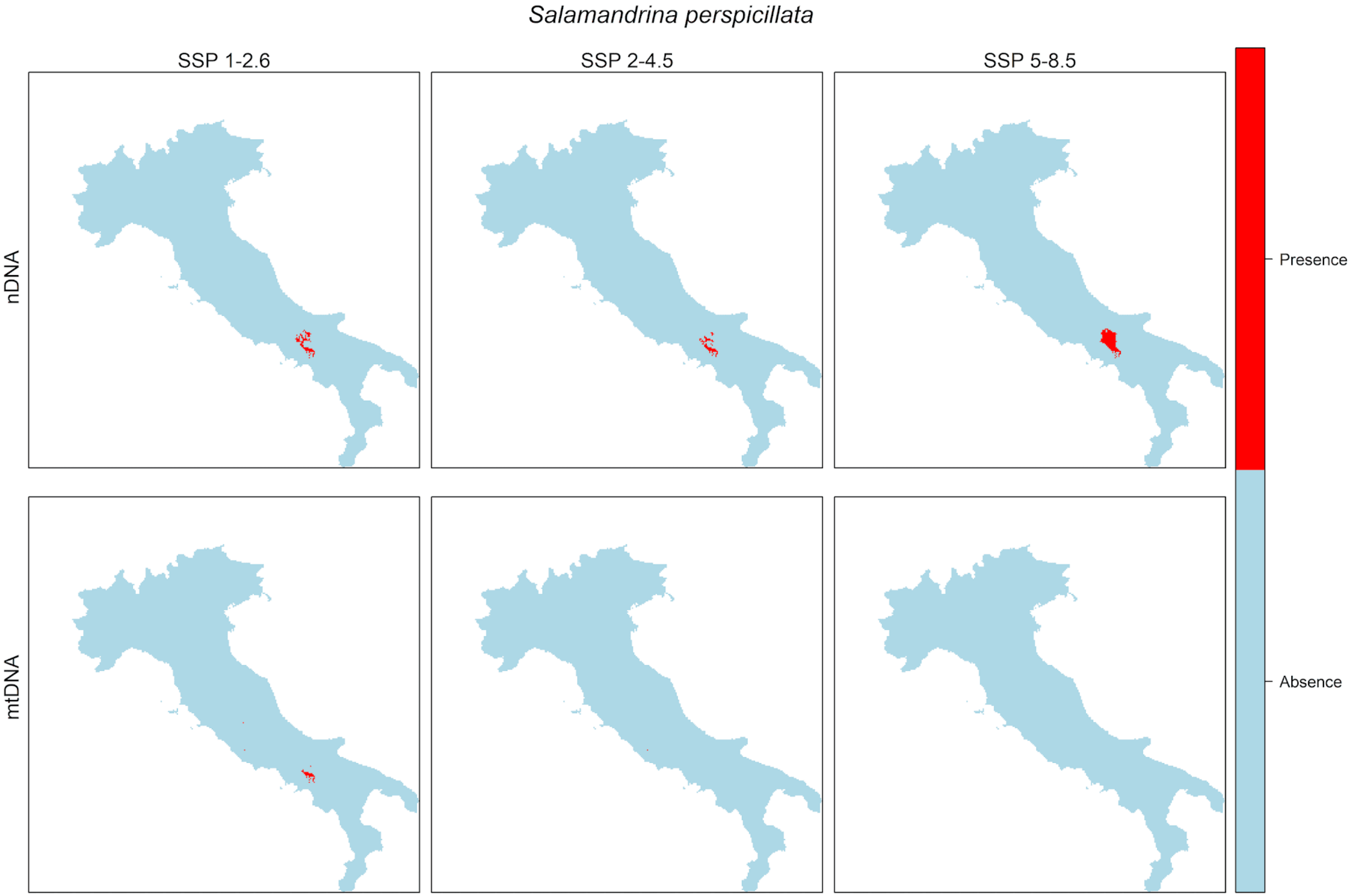


***Figure S18:*** *Climate refugia for mtDNA and nDNA hotspots of genetic diversity according to scenarios SSP 1-2.6, SSP 2-4.5, SSP 5-8.5 for* Salamandrina perspicillata.

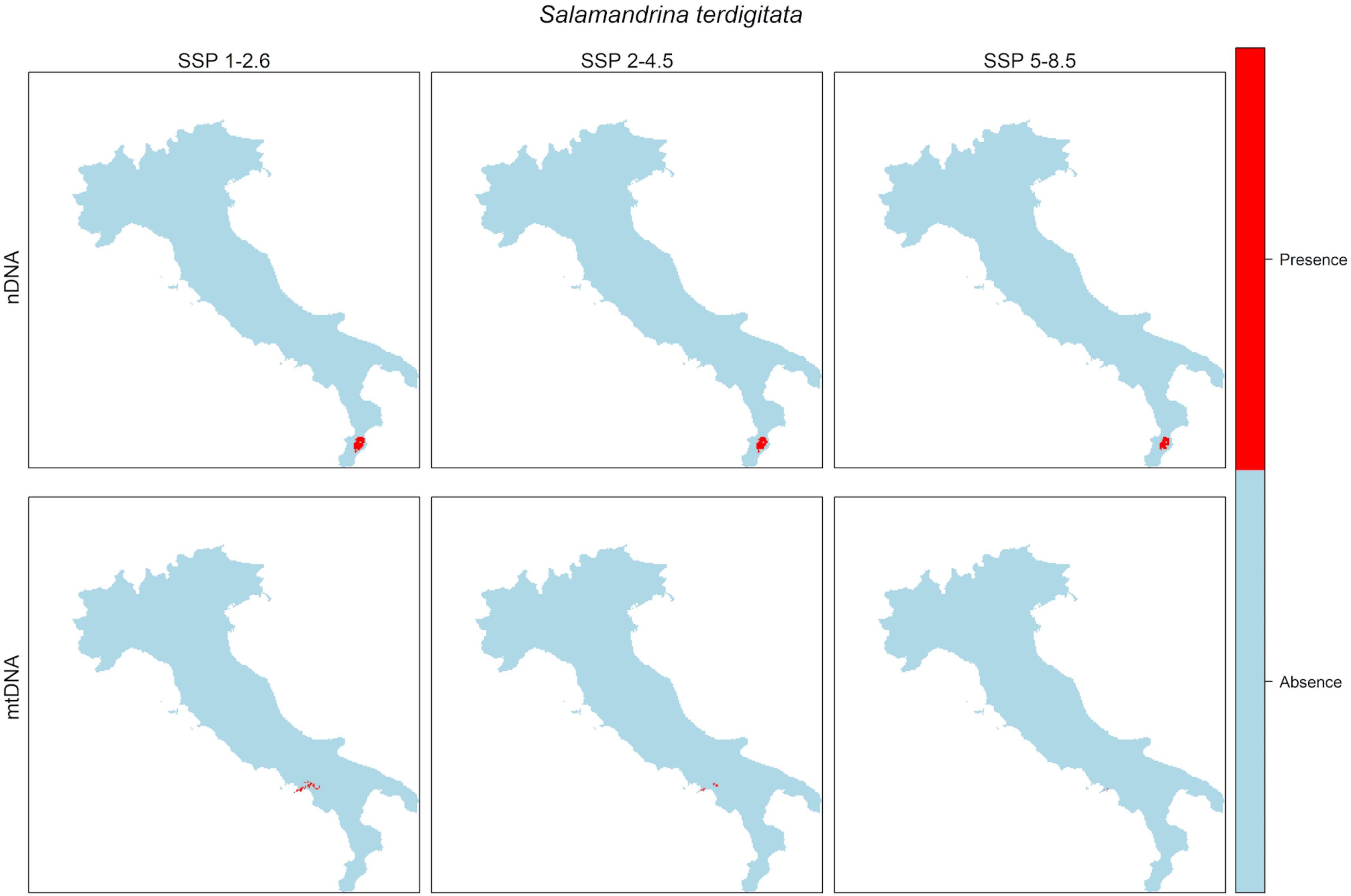


***Figure S19:*** *Climate refugia for mtDNA and nDNA hotspots of genetic diversity according to scenarios SSP 1-2.6, SSP 2-4.5, SSP 5-8.5 for* Salamandrina terdigitata.

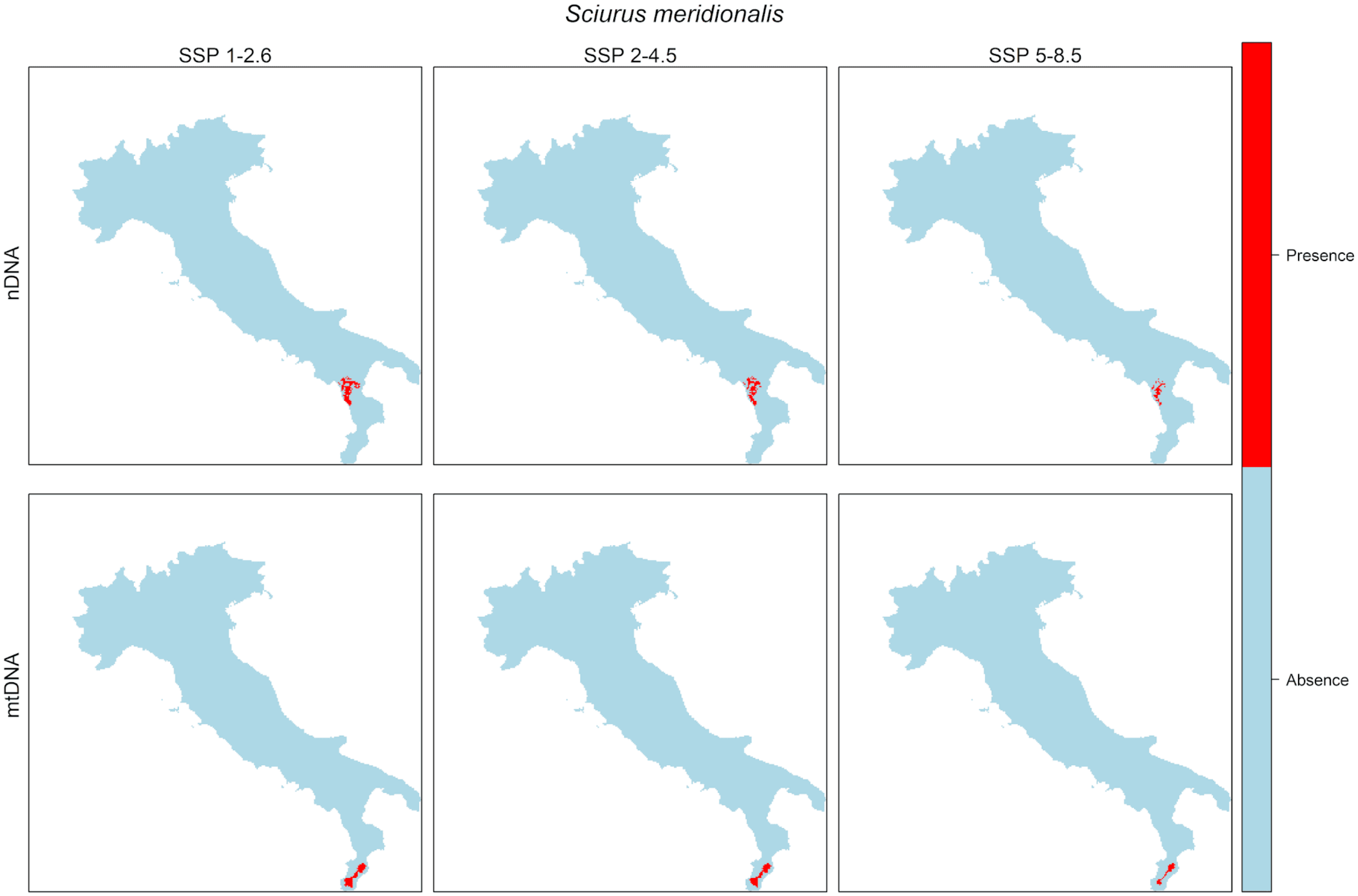



***Figure S20:*** *Climate refugia for mtDNA and nDNA hotspots of genetic diversity according to scenarios SSP 1-2.6, SSP 2-4.5, SSP 5-8.5 for* Sciurus meridionalis.

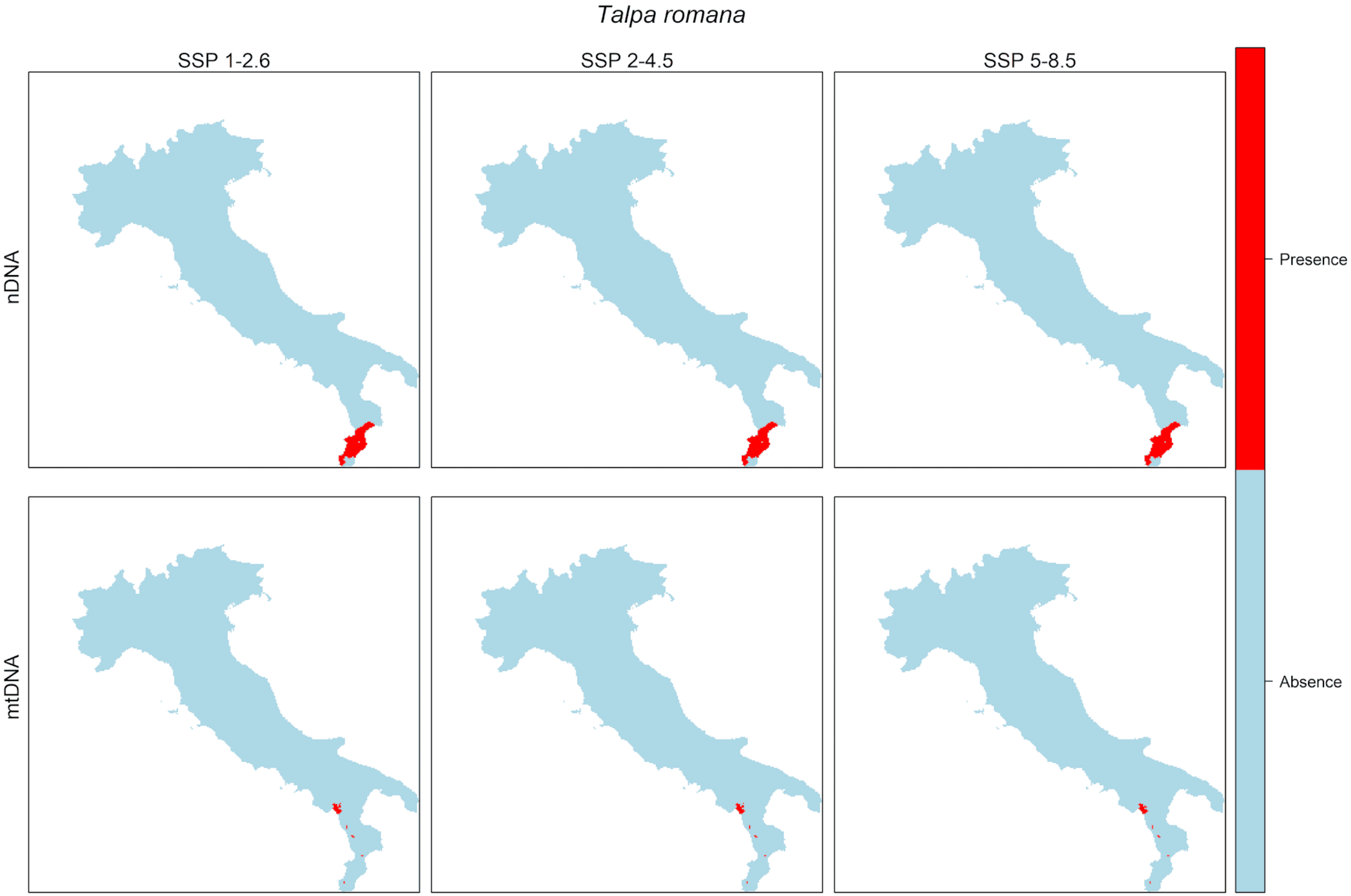


***Figure S21:*** *Climate refugia for mtDNA and nDNA hotspots of genetic diversity according to scenarios SSP 1-2.6, SSP 2-4.5, SSP 5-8.5 for* Talpa romana.

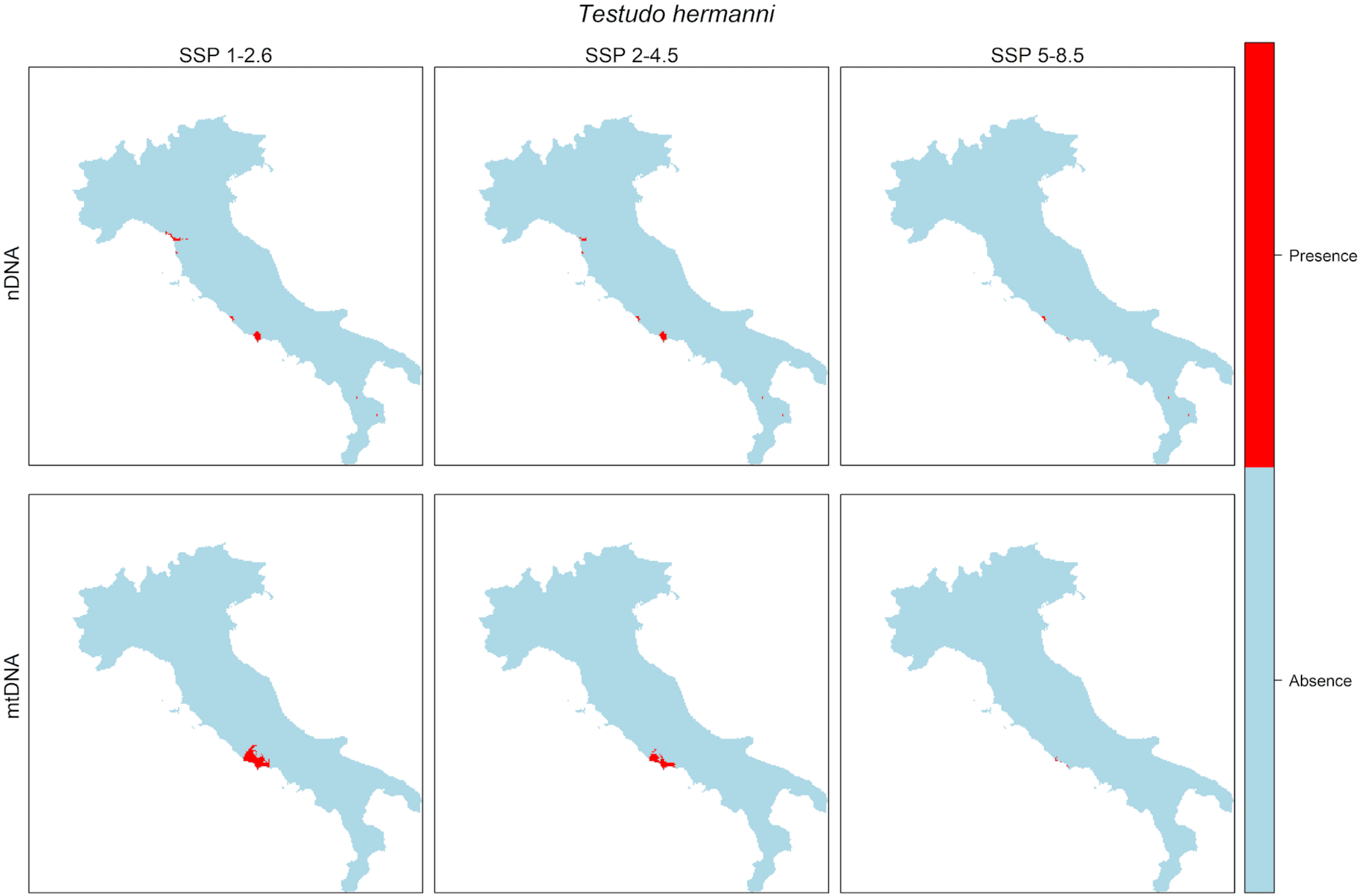


***Figure S22:*** *Climate refugia for mtDNA and nDNA hotspots of genetic diversity according to scenarios SSP 1-2.6, SSP 2-4.5, SSP 5-8.5 for* Testudo hermanni.

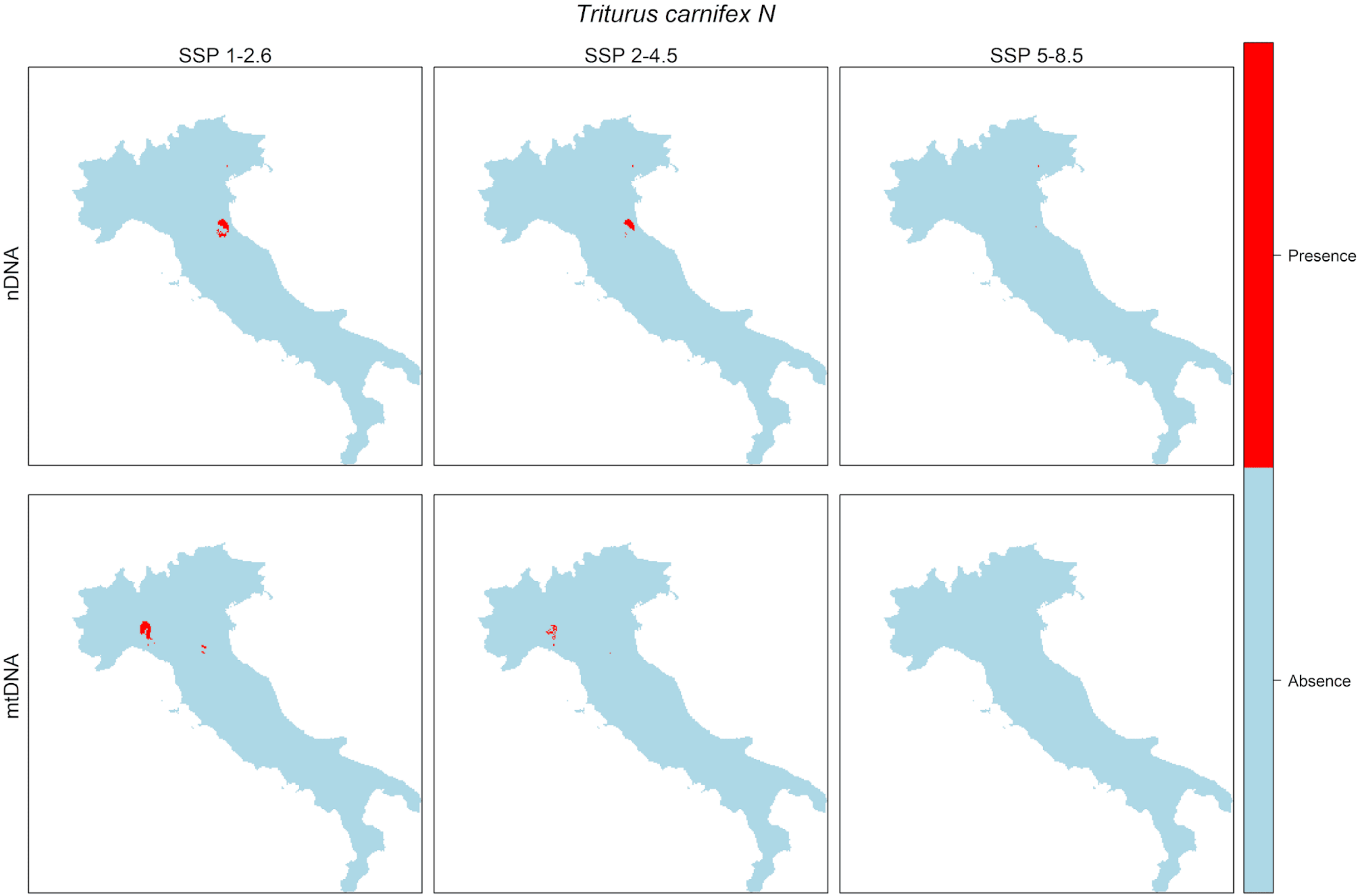


***Figure S23:*** *Climate refugia for mtDNA and nDNA hotspots of genetic diversity according to scenarios SSP 1-2.6, SSP 2-4.5, SSP 5-8.5 for* Triturus carnifex N.

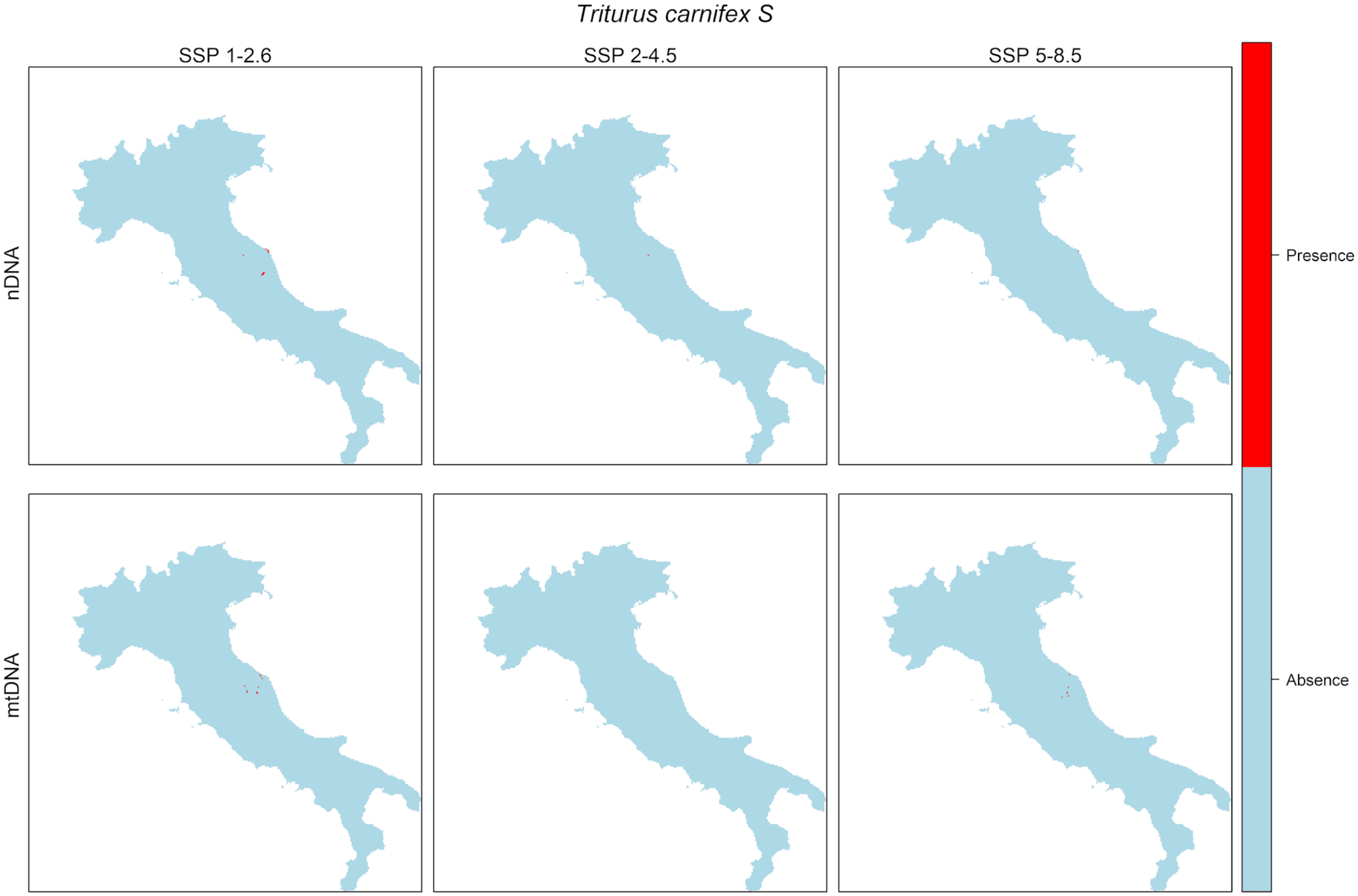


***Figure S24:*** *Climate refugia for mtDNA and nDNA hotspots of genetic diversity according to scenarios SSP 1-2.6, SSP 2-4.5, SSP 5-8.5 for* Triturus carnifex S
